# Serum-Free 3D Culture and Single-Cell Analysis Platform Reveals Lactic Acid Driven Cell State Changes in Nucleus Pulposus Cells

**DOI:** 10.64898/2026.12.20.775608

**Authors:** Michele Bou Khalil, Austin J Boie, Arthur J Michalek, Thomas Lufkin, Petra Kraus

**Affiliations:** Department of Biology, Clarkson University, Potsdam, New York, United States of America; Department of Mechanical & Aerospace Engineering, Clarkson University, Potsdam, New York, United States of America

## Abstract

**Background:** Cells in the nucleus pulposus (NP) of an intervertebral disc (IVD) reside sparsely distributed amongst expansive extracellular matrix. To mimic NP conditions in vitro monolayer culture is not sufficient. Heterogeneity of NP cells further requires assessment beyond bulk cell analysis. Lactate accumulation is known to affect NP matrix metabolism and degeneration in vivo, and high lactic acid has been linked to NP-cell senescence during IVD degeneration.

**Methods:** We combined serum-free 3D agarose culture with single cell analysis of RNA in situ hybridization (scRISH) for NP cell phenotyping to assess donor and context variability impacting NP cell transcription.

**Findings:** We established reproducibility for *Alkaline phosphatase* (*ALPL*)*, Aggrecan (ACAN*), and *SRY-box transcription factor 2 (SOX2)* expression across donors and/or experiments in primary NP cells cultured in serum-free 3D agarose in the context of homeostatic or degenerate lactic acid concentrations alongside substantial donor and cell-line dependent heterogeneity for several senescence-, stress-, and differentiation-associated transcripts. Additionally, in a mechanistic comparison with osmotically and pH balanced lactate, NP cells exhibited reproducible but context-dependent transcriptional cell-state-associated responses.

**Conclusion:** Combining serum-free 3D agarose culture with scRISH is a versatile tool for NP cell phenotyping. Recurring directional changes in *SOX2* and *ALPL* transcript levels suggest selective transcriptional responses potentially associated with altered cell state. Responses of the senescence-associated marker *P16* were donor- and culture-context-dependent.

**Competing Interest Statement:** The authors declare no competing interest.

## BACKGROUND

Low back pain is a huge socio-economic burden worldwide, and intervertebral disc degeneration (IVDD) is a major contributor [1–9]. Each intervertebral disc (IVD) is comprised of a hydrogel-like inner nucleus pulposus (NP) rich in extracellular matrix (ECM) that is encapsulated in a fibrous annulus fibrosus (AF) and flanked by cartilaginous endplates [10–12]. The IVD is part of a metameric arrangement of the axial skeleton, alternating with adjacent vertebral bodies [13, 14] (Figure 1). Formation of the axial skeleton is driven by a critical interplay between paraxial mesoderm-derived somites and the notochord, a transient signaling center giving rise to the NP [15–21]. The NP’s immune-privileged, low-cell-density environment provides a challenging microniche [9]. Progressive loss or trans-differentiation of notochord cells in the human and bovine IVD coincides with the onset of IVDD, while spontaneous onset of murine IVDD is uncommon [22–25]. The healthy mature disc is largely avascular, therefore NP cells depend on diffusion for nutrients and metabolic waste removal. IVDD is accompanied by the expression of inflammatory markers such as members of the interleukin or tumor necrosis family and signaling factors such as nerve growth factor, and ECM degrading enzymes. ECM synthesis represented by collagens and proteoglycans declines and complex events of the senescence-associated secretory phenotype (SASP) gain in importance [4–8, 26–32]. The mechanisms that translate the altered metabolic environment into progressive tissue dysfunction remain poorly defined. Identifying those mechanisms is essential for developing interventions that modify degeneration rather than merely treating its clinical outcome.

**Figure 1:**
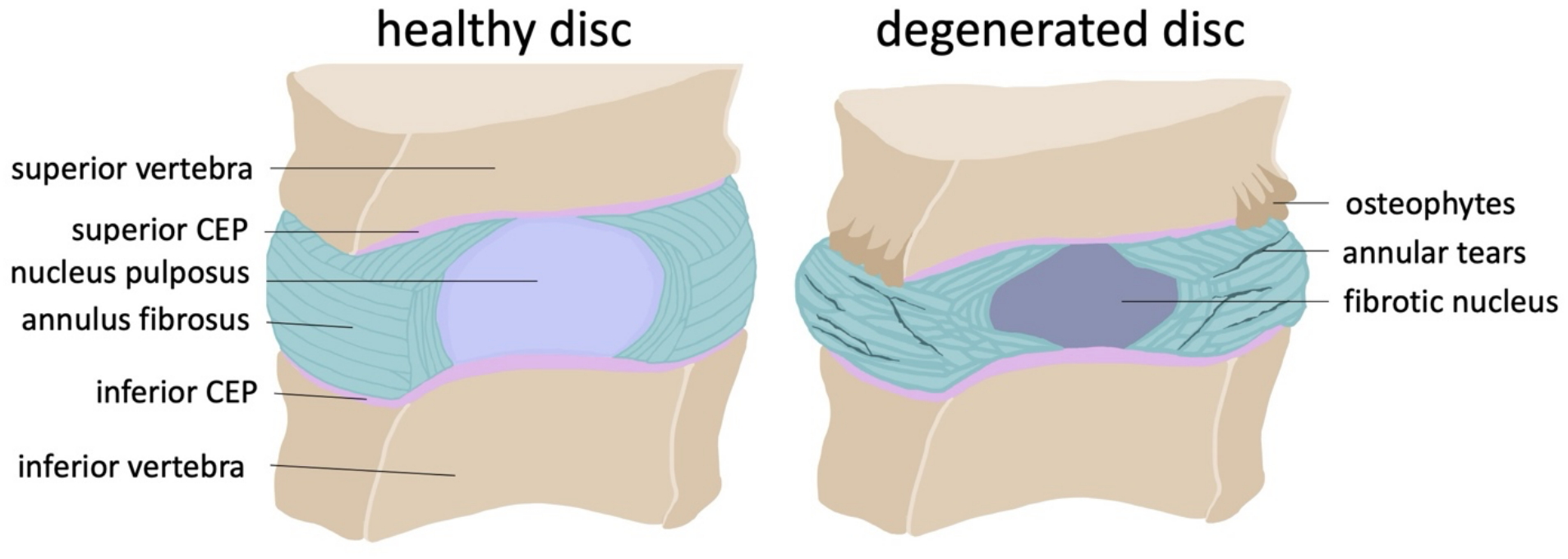
Schematic of a healthy and degenerated intervertebral disc (IVD). The IVD is an organ in the axial skeleton involved in shock absorption and mobility of the spine. Aging and injuries contribute to disc degeneration, a common degenerative ailment. CEP: cartilage endplate.

Recently lactate in the degenerating NP gained interest beyond its role in acidification [33–37]. NP cells normally rely heavily on glycolysis and therefore produce lactic acid even under physiological conditions. Impaired metabolite clearance during degeneration can further increase its local concentration. Anaerobic lactic acid fermentation and proton generating oxidative phosphorylation (OXPHOS) lower the pH to ∼7.1-7.2 [38–41]. Degeneration leads to ECM loss, impaired transport, altered mechanical loading, and accumulation of metabolites such as lactic acid (LA). During progressive IVDD, the pH can drop to 6.2 and reach ∼5.5 in most severe cases [42] while the LA concentration increases from ∼2mM to ∼15mM [42–45]. Lactate accumulation is usually considered together with extracellular acidification, and most experimental studies consequently alter lactate and pH simultaneously. This approach cannot distinguish cellular responses to lactate itself from responses caused by excess protons. That distinction is mechanistically important. Recently, lactate is regarded as more than an acidic metabolic waste product. Lactate can act as a metabolic substrate, signaling molecule, and epigenetic modifier through lactylation [46]. Degeneration-associated lactate could therefore actively alter the NP-cell phenotype in addition to damage caused by severe acidity. Establishing whether lactate has osmolarity- and pH-independent effects will revise the prevailing interpretation of the degenerative metabolic environment and reveal processes that would be missed by strategies directed only at correcting acidity.

Signaling and transcription factor networks governing axial skeleton and IVD development have been identified in genetically engineered mouse models by us and others [47]. Mature rodent and non-rodent NP cell populations differ. Rodents retain densely packed notochord cells into adulthood, in humans these cells are lost by ∼10 years of age, and in bovine NPs they disappeared by birth [48]. The mature human and bovine NP cell population is heterogeneous and no longer dominated by notochord cells. Bovine coccygeal IVDs are accepted models for young human IVDs, though mechanistically, human IVDs experience a higher physiological load over their lifetime than tetrapods. Despite advances in single-cell RNA sequencing, foundational knowledge gaps persist regarding NP cell heterogeneity and cell identity shifts as the IVD ages and degenerates. More critically, past in vitro studies often depended on 2D monolayer culture, which drives rapid NP de-differentiation, changes in cell proliferation, loss of phenotypic markers and a transcriptomic drift (e.g., *Krt18*, *Krt19*, *Acan, Col2a1*) [44, 49, 50]. Though 3D organoid cultures, pellet culture, calcium (Ca^2+^) alginate beads and transglutamase crosslinked gelatine hydrogels exist (mostly for tumor or stem cell culture), their cell density and effects on signaling pathways is of concern [44]. Gradual Ca^2+^-release from Ca^2+^-alginate gels could increase pro-inflammatory cytokines and generally interfere with intracellular Ca^2+^ signaling. We previously identified several players of the Ca-signaling pathway expressed in NP cells at medium to high levels [51]. External Ca^2+^ could dysregulate normal intracellular Ca^2+^ signaling [52–54]. Agarose was therefore selected as a thermally gelled scaffold that permits 3D cell culture without introducing Ca^2+^-dependent crosslinking. Here we combine this 3D culture approach with RNA in situ hybridization and single cell analysis (scRISH) to study the influence of increased lactic acid and lactate on selected NP cell transcripts.

## MATERIAL AND METHODS

### Ethics statement

No IRB is required since no human materials or subjects were used. No live animals were used. The work is in line with the ARRIVE guidelines 2.0 and is covered under IACUC protocol/approval number 19−04, approved 10/24/2021. Project title: Analysis of Gene Expression. Institution: Clarkson University.

### Cell isolation and expansion

Tails were retrieved from local abattoirs, and coccygeal IVDs were retrieved as previously described [55] (Figure 2). The sex distribution of available donors reflects the regional slaughter population, which is expected to be predominantly female, and cannot be prospectively balanced by investigators. Donors were not selected or excluded on sex. Sex was recorded from source information and confirmed by *SRY* PCR (forward primer: 5’-GTCCAGCTGTGGTACAGCAACA-3’, reverse primer: 5’-GATCACGGACTGTGACCGGC-3’, product size: 509bp). IVDs were isolated and the central NP was separated from surrounding tissue, minced and placed in culture as previously described [25]. Primary cells were derived from the coccygeal NP tissue, briefly expanded in monolayer culture (DMEM, 10%FBS, low glucose [1g/L]) (D10L) and stored in liquid nitrogen at low passage numbers (p2/p3) [56].

**Figure 2:**
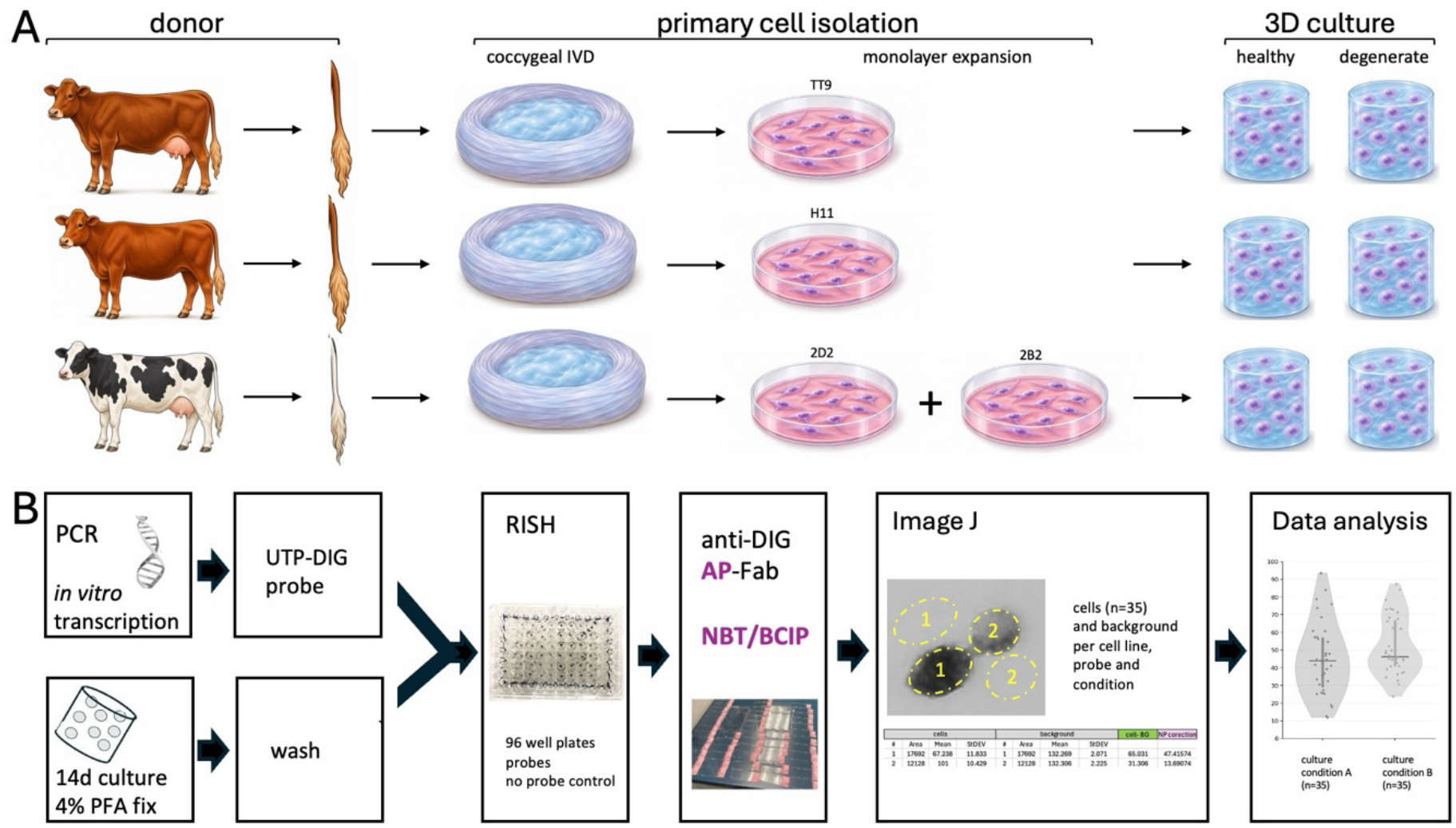
Experimental workflow. A: Tails from three different adult bovine donors were used for the generation of nucleus pulposus cell lines. Cells were briefly expanded in 2D and then embedded in agarose for 3D culture and RNA in situ hybridization (RISH). Cells mounted on glass slides were subjected to ImageJ analysis. Generative AI (ChatGPT, OpenAI) was used to create non-data-bearing schematic illustrations. All scientific content, anatomical interpretation, figure assembly, and final editing were performed and reviewed by the authors.

### Rheometer testing

Testing was performed using a TA Instruments AR 2000 Rheometer equipped with flat, sandpaper covered plattens and a humidified test chamber. Acellular specimens were 5mm in diameter and 2.5mm in thickness. Specimens included adult bovine NP (n=4) and agarose gels at 1% (n=3), 2% (n=4), and 4% (n=2). The test protocol consisted of a five minute equilibration under .1N axial load, followed by a strain sweep from 1-10% at 0.5Hz. Testing was performed at room temperature. Storage Modulus (a measure of material elastic stiffness) and Loss Modulus (a measure of material viscosity) were calculated by the rheometer’s control software.

### 3D agarose culture

A total ∼5×10^6^ NP cells per donor (biological replicates) were resuspended in 1x PBS and embedded in agarose (Sigma) to a final of 2%. Cells were not pooled. Cylinders of 2.5mm height and diameter, with ∼3000 cells per cylinder were produced with a sterile biopsy puncher (Figure 2). Cylinders (n=100/well) were cultured for 14 days (d) in 6-well plates with 5mL serum-free DMEM medium and low [1g/L] glucose (D0L) medium. Each donor contributed constructs to homeostatic (0-2mM) and degenerate (15-20mM) lactic acid (LA) or sodium-lactate conditions at matched pH and osmolarity (NALA), 13mM NaCl was added to the homeostatic (2mM NALA) batch to balance osmolarity; pH was adjusted to physiological conditions (pH7-7.5) [57]. Extracellular pH was monitored using colorimetric pH indicator strips (Sigma) with limited resolution (Supplementary Figure S1). Medium was changed every 48h. At the end of the 14d culture cylinders were fixed in 4% paraformaldehyde (PFA).

### RNA in situ hybridization with single cell resolution (scRISH)

Transcript analysis at 14d was conducted in 96-well plates with one cylinder/well using alkaline phosphatase (AP) conjugated antibodies to digoxigenin (DIG) labeled antisense probes [58]. The chromogenic AP reaction was carried out for 1h on ice, in the dark. Levamisole inhibited endogenous AP in the last wash and during the stain. After AP-RISH cylinders were PFA fixed and mounted on glass slides. Imaging was carried out with a Motic BA310 compound microscope (Carolina Biological). Images at 400x were converted to 8bit and analyzed in ImageJ. For each cell the immediate adjacent background was measured and subtracted (Figure 2). A “no probe” AP-RISH experiment was conducted per 96-well plate, cell line and culture condition for further normalization (n∼35 cells each). Normalized mean intensity reflected expression. Reagent details were listed in [59]. Primers for the generation of scRISH probes are listed in Table 1.

**Table 1:**
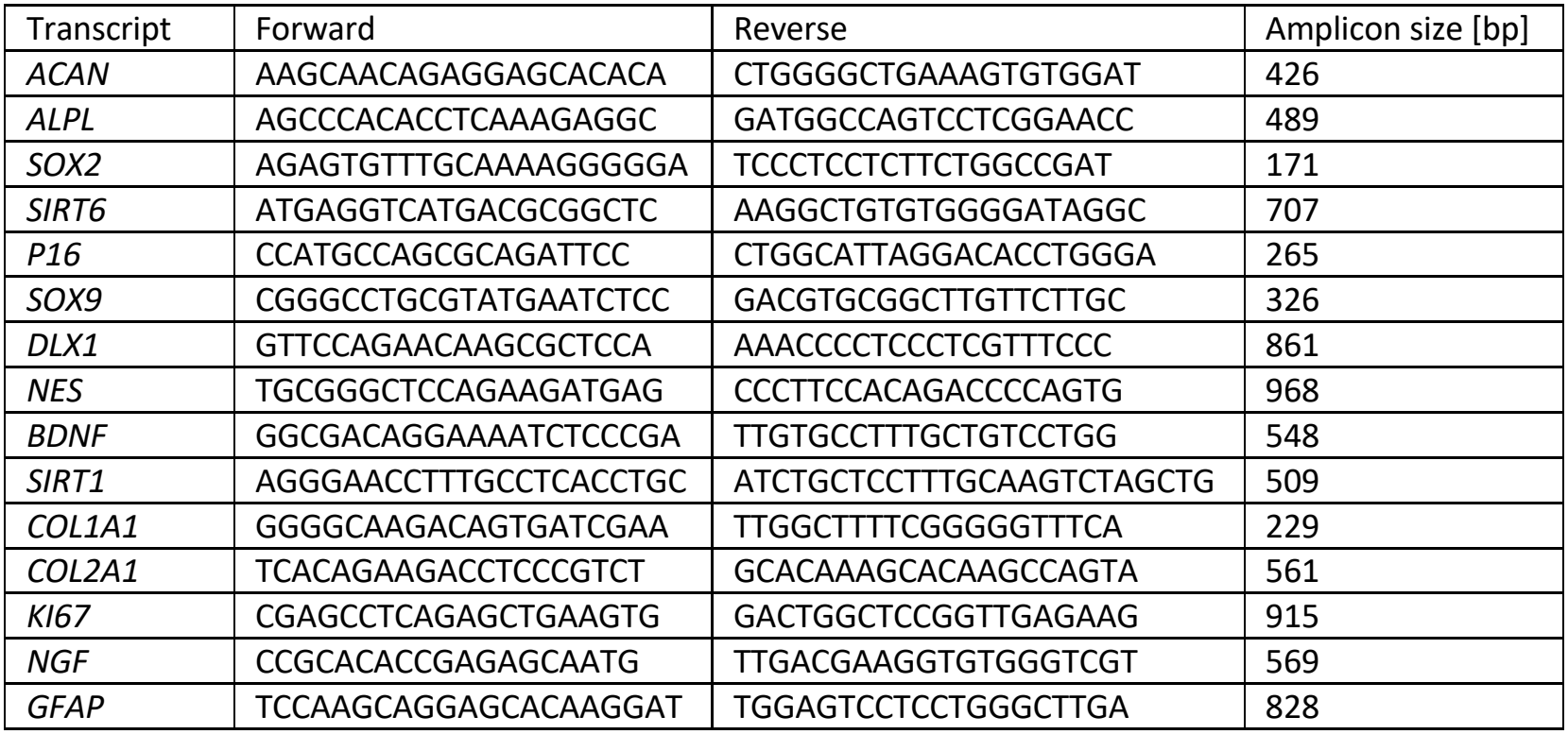
Primer for scRNA probe generation. Note the reverse primers carry a T7 promoter sequence (not shown). Probes were generated as previously described [60].

### Quantitative reverse transcription polymerase chain reaction (qRT-PCR)

RNA was extracted from 10 cylinders (∼ 3×10^4^ cells) per sample with RNAeasy Mini kit (QIAGEN)). RNA quantity and integrity was determined with a Qubit 2.0 Fluorometer (TFS)). RevertAid FirstStrand cDNA synthesis kit (TFS) was used for reverse transcription (RT). The ΔΔCT method was used for relative quantitation of *Acan* expression with *B2M* as endogenous control; a no-RT control assessed genomic DNA contamination. Primers are listed in table 2.

**Table 2:**
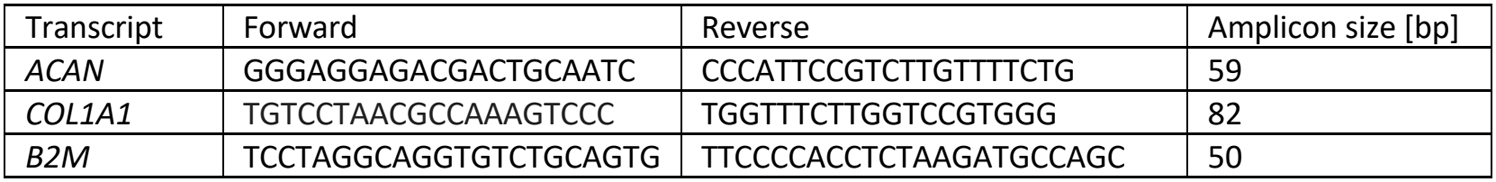
Primer for qRT-PCR.

### Data analysis and statistics

Three independent bovine donors served as biological replicates and results were reported separately for each donor. No sex-specific conclusions were drawn due to the limited number of donors. Within-donor comparisons of transcript levels between treatment conditions were based on paired experimental design. Agarose cylinders and embedded cells derived from the same donor were considered nested subsamples and not treated as independent biological replicates. As a guide for cellular sampling power calculation (standardized effect size of Cohen’s *d* = 0.70, two-sided unpaired *t*-test, α = 0.05, 80% power, equal group sizes) suggested a sampling of approximately 34 observations per condition, therefore ∼35 individual cells were analyzed per cell line, transcript and culture condition to characterize the heterogeneity of transcript levels. This calculation did not establish statistical power at the biological donor level. Treatment-associated changes in relative transcript levels were calculated as the difference between mean normalized intensities under high and low lactic acid (LA) or sodium lactate (NALA) concentrations: Δ = high [LA or NALA] – low [LA or NALA]. Heatmaps were generated using a color scale centered at zero, with positive differences in red, negative differences in blue, and missing data in gray. Numerical Δ values were noted within each heatmap tile. Violin plots were used to visualize the distribution and heterogeneity of individual cellular transcript levels. Single-cell transcript distributions were tested for multimodality using Gaussian mixture modeling and Hartigan’s dip test.

One- and two-component Gaussian mixture models were compared using the Bayesian information criterion (BIC). Hartigan’s dip test was performed using the Python package diptest (version 0.12.0), and Gaussian mixture modeling was conducted using scikit-learn (version 1.6.1). P-values were adjusted for multiple comparisons within each experiment using the Benjamini–Hochberg procedure to control the false discovery rate. Due to the nested nature of our single-cell measurements, these analyses were considered exploratory. Data visualization was performed using Python code developed with assistance from ChatGPT (OpenAI). Data organization, scientific interpretation, and verification of graphical representations were performed by the authors.

### Data availability

All datasets will be provided as supplementary material with this manuscript.

## RESULTS AND DISCUSSION

### Rheometer testing of bovine NP tissue and agarose gels

Both Storage Modulus and Loss Modulus increased with increasing agarose concentration. For both agarose gel and NP tissue, Storage Modulus decreased with increasing strain amplitude. Loss Modulus went up with increasing strain for agarose gels, but down for NP tissue. All of these values are in the approximate ranges reported in the literature [61, 62]. For the purposes of a static tissue culture, Storage Modulus is likely the more relevant property to match. 2% agarose gel may be considered a match for native NP tissue.

**Figure 3:**
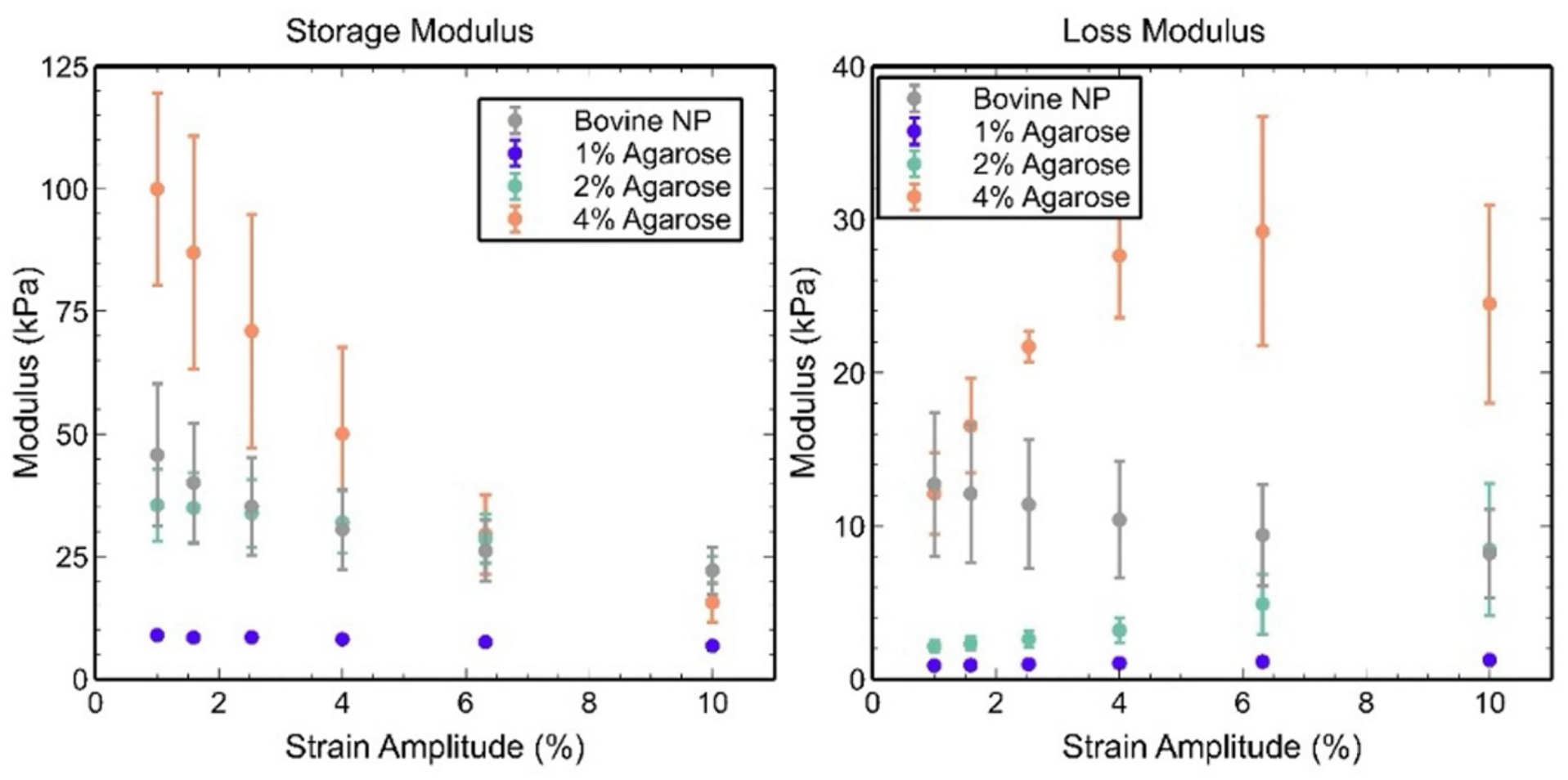
Rheometer testing of bovine nucleus pulposus (NP) tissue and agarose gels of various concentrations.

### Cross-donor responses to healthy and degenerate extracellular lactic acid concentrations

Our scRISH approach allowed two types of biological observation: (1) Variation between animals exposed to identical experimental conditions, and (2) variation between individual cells within an animal. Importantly, exposing NP cells to 15mM lactic acid (LA) within our 3D agarose scaffold did not simply suppress transcription globally, instead cell transcription responded in two major ways – concordant and discordant. Uniform response to degenerate LA concentrations across bovine NP primary cell lines from three donors was reflected by decreased transcript levels for the proteoglycan *Aggrecan (ACAN)*, the cell commitment and differentiation marker *Alkaline phosphatase (ALPL)* and increased transcript levels for the important context dependent gate keeper of cell differentiation *Sry-box containing transcription factor 2 (SOX2)* (Figure 4). However, the discordant responses appeared gene- and cell-line dependent for *Sirtuin 6 (SIRT6),* a cell stress and metabolism indicator and *Cyclin Dependent Kinase Inhibitor 2A* (*CDKN2A* or *P16*) as part of a panel of cellular senescence markers (Figures 4 and 5); suggesting that NP cells originating from different donors may exhibit distinct transcriptional responses to increased LA, potentially reflecting heterogeneity and differences in their metabolic adaptation, differentiation-associated characteristics, and stress-response regulation. The findings raise awareness towards donor-specific responses when investigating metabolic adaptation in NP cells.

**Figure 4:**
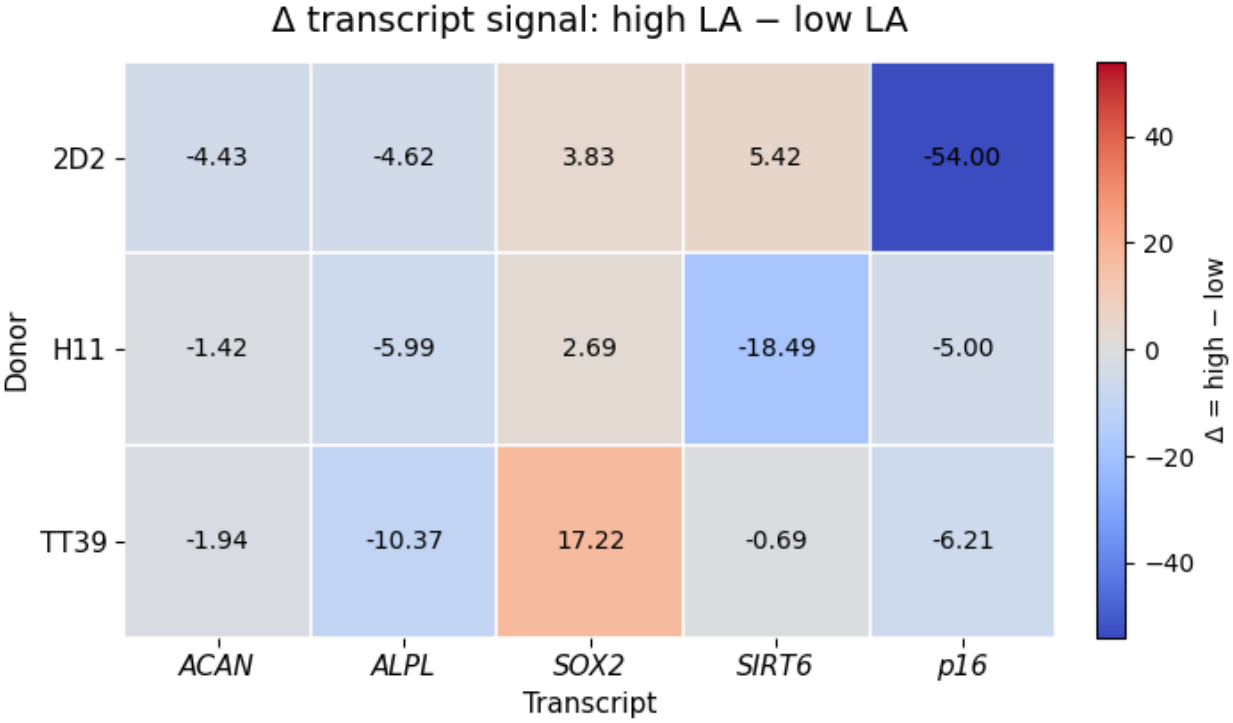
Heatmap illustration Δ transcript signal (high LA − low LA) for the three biological replicates. Same trends are noted for *ACAN, ALPL* and *SOX2* expression. All data was gathered from the same experiment. LA: lactic acid. Heatmaps were generated from Δ using Python code produced with assistance from ChatGPT (OpenAI). Plot formatting and data representation were reviewed and verified by the authors.

**Figure 5:**
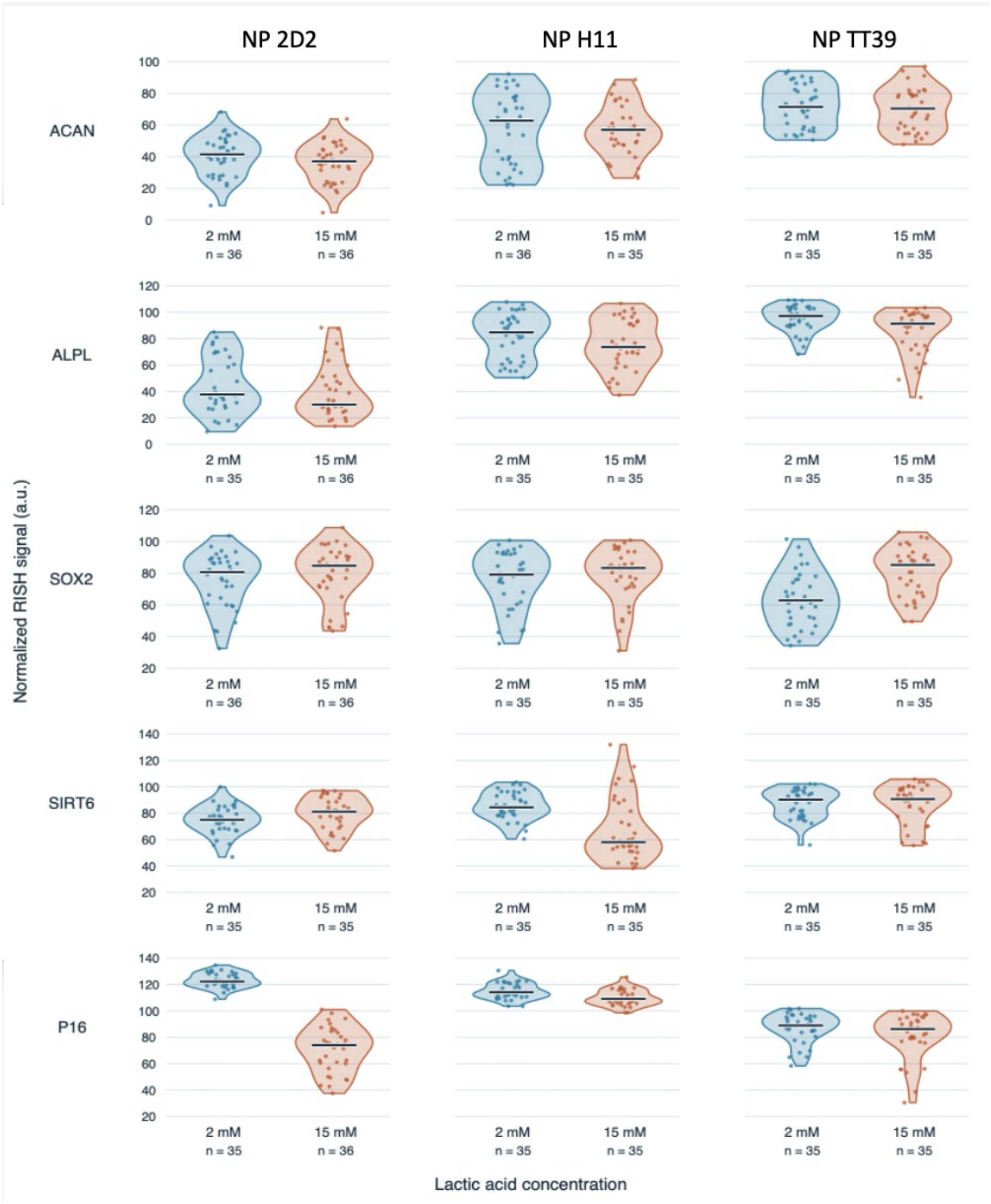
Single cell RISH based cross-donor response to healthy versus degenerate lactic acid (LA) concentrations in serum-free 3D culture. Single cells from three donors were analyzed by RISH post 3D agarose culture in serum-free media containing healthy (2mM) and degenerated (15mM) lactic acid concentrations for three adult bovine donors for nucleus pulposus (NP) cells (2D2, H11 and TT39). Violin plots were generated from the scRISH data using Python code produced with assistance from ChatGPT (OpenAI). Plot formatting and data representation were reviewed and verified by the authors.

As for the second type of observations, since each dot of a violin plot represents an individual cell analyzed by scRISH, a violin with two apparent bulges might reflect two cell states or phenotypes, responding and non-responding populations, different cell-cycle or differentiation states, or pre-existing heterogeneity within the primary NP cell culture. The single-cell distributions suggested multimodality, hence heterogeneity and the possible presence of transcriptionally distinct cell populations for *ACAN*, *ALPL*, and *P16* (Figure 5). Gaussian mixture modeling and Hartigan’s dip test was applied to assess departure from unimodality similar to our previous work [63]. Gaussian mixture modeling favored two-component distributions for several transcript-condition combinations, including *ALPL* and *P16* in TT39 cells exposed to 15 mM LA. However, Hartigan’s dip test provided insufficient evidence to establish departure from unimodality. It remains of interest that scRISH data could reveal heterogeneity and candidate multimodal distributions in degenerate LA conditions for one of the donors, information that would be lost from bulk transcript analysis such as qRT-PCR.

### Responses to degenerate lactic acid concentrations in independently established NP cell lines from the same donor

Different responses to increasing extracellular LA concentrations by a second cell line from the same donor raised several interesting possibilities: (1) Differences in the original cellular populations and cellular compositions (natural heterogeneity), (2) differences arising during cell isolation or expansion, or (3) different degrees of metabolic adaptation to lactate. Responsiveness to extracellular lactic acid may not only vary between donors but also between independently established cell lines from the same donor. The two independently established primary bovine NP cell lines (2D2 and 2B2) derived from the same donor, revealed distinct transcriptional responses to elevated LA (20 mM). Both cell lines exhibited a reduction in *ALPL* expression and a modest increase in *Sirtuin 1* (*SIRT1*), a cellular energy sensor involved in metabolic switching. Of note, *SIRT1*, which was represented on each of the two 96-well plates in this experiment showed the same trend. In contrast, *SRY-box transcription factor 9* (*SOX9*) and *SIRT6* demonstrated opposing responses: Both markers increased in 2D2, and decreased in 2B2, suggesting differences in the regulation of chondrogenic-associated transcription, as well as metabolic or epigenetic stress responses. These observations highlight the importance of cellular heterogeneity when investigating extracellular LA mediated impact on the NP cell phenotype. This second experiment at slightly different LA concentrations (0 versus 20 mM rather than 2 versus 15 mM) overall strengthens our data as several transcriptional changes recur: *ALPL* decreased, while *SOX2* and *SIRT6* transcript levels increased for 2D2 at degenerate [LA]. *ACAN* was not part of the panel in this experiment. Noteworthy was also the increase in *Nestin* (*NES*) in combination with increased *SOX2* for 2D2 cells as these are two genes commonly associated with a less terminally differentiated or progenitor-like cellular state. Though not directly comparable, this would fit the increased *SOX2* and decreased *P16* expression in the first experiment for this cell line, indicating experimental reproducibility.

Though from the same donor, it appears that for cell line 2D2 elevated extracellular LA resulted in reduced *ALPL*, *NGF* and *BDNF* transcripts alongside increased *SOX9, SOX2*, *NES*, *GFAP*, *DLX1*, *SIRT1* and *SIRT6* suggesting a coordinated shift from matrix-producing activity toward a more plastic and stress-adaptive transcriptional state. However, for cell line 2B2 elevated LA decreased *ALPL*, *SOX9, SIRT6, NES,* and *GFAP* while increasing *SIRT1, SOX2, DLX1* and neurotrophic genes *NGF* and *BDNF*, consistent with a shift toward a more stress-adapted, plastic and potentially degeneration-associated transcriptional state. Hence, LA does not push every NP cell population into one universal state but may reveal pre-existing differences in how NP cells adapt to metabolic stress.

Although Gaussian mixture modeling identified candidate two-component distributions, no distribution showed statistically significant departure from unimodality following Benjamini–Hochberg correction for multiple testing.

**Figure 6:**
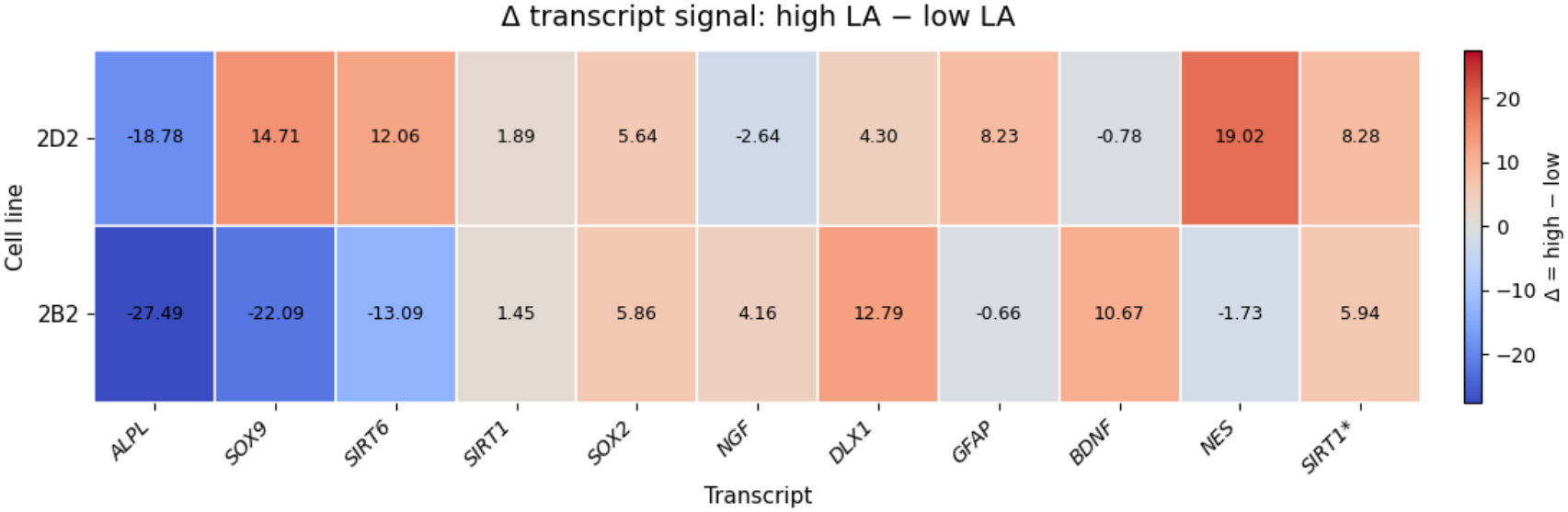
Heatmap illustration of Δ transcript signal (high LA − low LA) for two cell lines isolated from the same donor. *ALPL* and *SOX2* continued to move in the same direction in both lines, while *SOX9, SIRT6,* and *NES* were discordant. All data was gathered from the same experiment by the authors. * *SIRT1* was assayed twice (additional 96-well plate) showing the same trend. LA: lactic acid. Heatmaps were generated from Δ using Python code produced with assistance from ChatGPT (OpenAI). Plot formatting and data representation were reviewed and verified by the authors.

**Figure 7:**
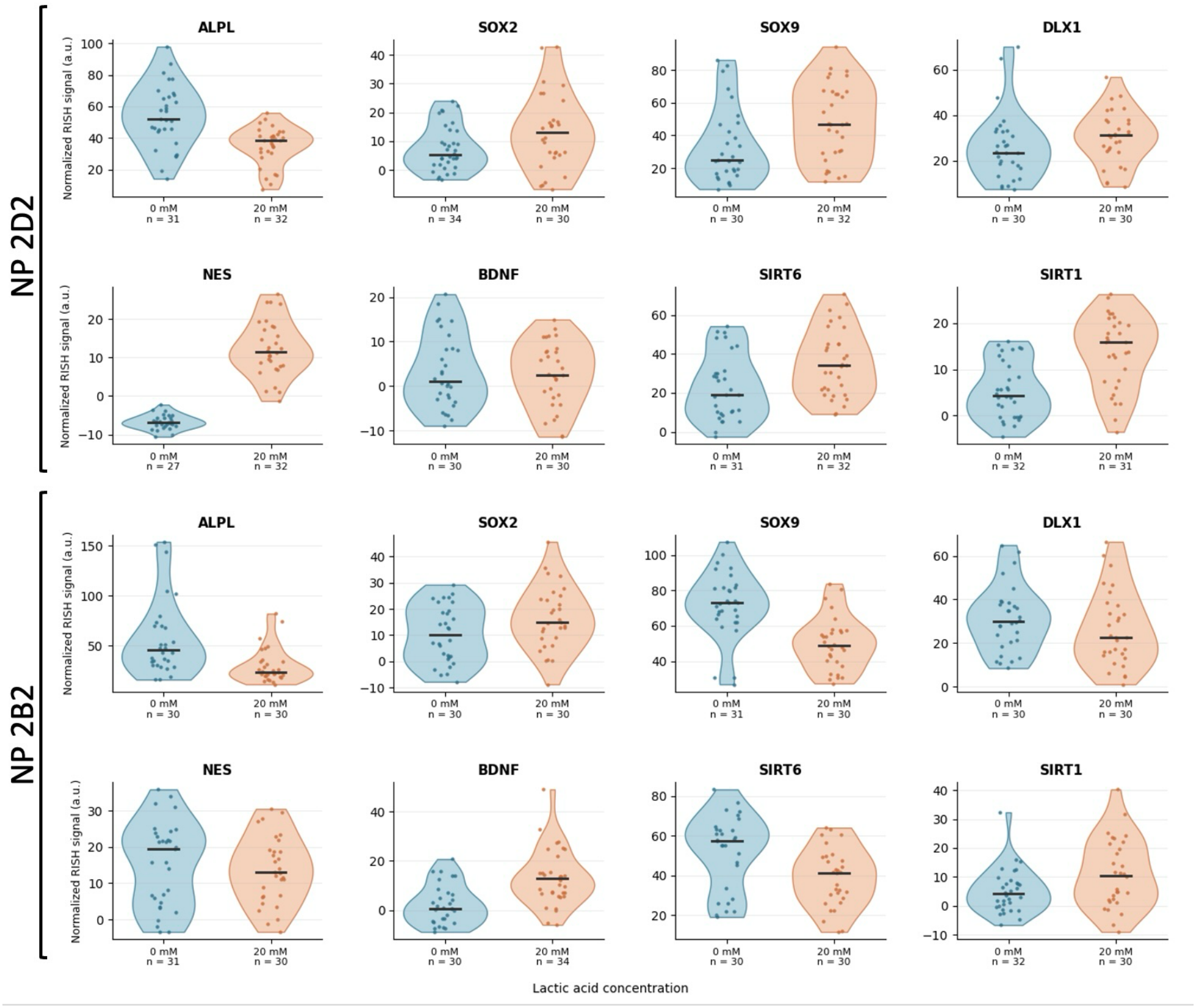
Single cell RISH based intra-donor response to healthy versus degenerate lactic acid (LA) concentrations in serum-free 3D culture. scRISH post 3D agarose culture in serum-free media containing healthy (0mM) and degenerated (20mM) LA concentrations for two cell lines (2D2, 2B2) derived from one adult bovine donor for nucleus pulposus (NP) cells. This established experimental reproducibility and demonstrated within-donor heterogeneity. Violin plots were generated from the scRISH data using Python code produced with assistance from ChatGPT (OpenAI). Plot formatting and data representation were reviewed and verified by the authors.

### Responses to degenerate lactate concentrations in balanced osmolarity and physiological pH

The 2D2 limited data set from our mechanistically controlled experiment intended to distinguish transcription related effects associated with extracellular LA exposure from effects that reflect lactate/osmolarity (NALA). Consistent with prior reports that elevated lactate is associated with reduced proteoglycan and matrix synthesis in NP cells [33–37] and findings from our previous experiments, *ACAN* transcripts decreased from 2 to 15 mM in both LA and NALA conditions. Exemplary, we confirmed this decrease through qRT-PCR bulk transcript analysis using *B2M* as endogenous control (Supplementary Figure S2). The similar directional response to LA and NALA suggested that this effect may be related, at least in part, to lactate exposure rather than extracellular acidification alone. *ALPL* expression regulation was less pronounced in this third experiment. *SIRT6* was decreased with higher concentrations in both LA and NALA, which argues against a LA-specific effect. *P16* differed from our first experiment in its response to elevated LA with a similar trend for NALA and therefore should be considered more culture- or context-dependent. New to this panel were the collagens *COL1A1* and *COL2A1* which encode for structural proteins in the ECM of the NP. Both showed some increase under degenerate NALA concentrations. *COL1A1* increase can support a fibrotic adaption though increase in *COL2A1* by itself generally does not. Type II collagen is a major component of the NP matrix, and human proteomic studies report that COL2A1 tends to decline with progressive degeneration. However, early transient increase in *COL2A1* has been reported, therefore increased *COL1A1* and *COL2A1*could be consistent with matrix remodeling or an early fibrocartilaginous transition [64–68]. Cell proliferation marker *KI67* transcript levels were consistent with low proliferative activity. As a clear shortcoming of this experiment *SOX2* LA material/data was lost in the hybridization step and therefore it remains unclear whether the reversal of *SOX2* expression in degenerate NALA was an effect of balanced osmolarity and pH. Some transcriptional responses observed with LA were recapitulated by NALA and may be somewhat attributable to lactate itself rather than just extracellular acidification. Other transcripts showed divergent responses to LA and NALA, indicating that proton-associated effects, lactate transport, or other treatment-specific factors may also contribute.

**Figure 8:**
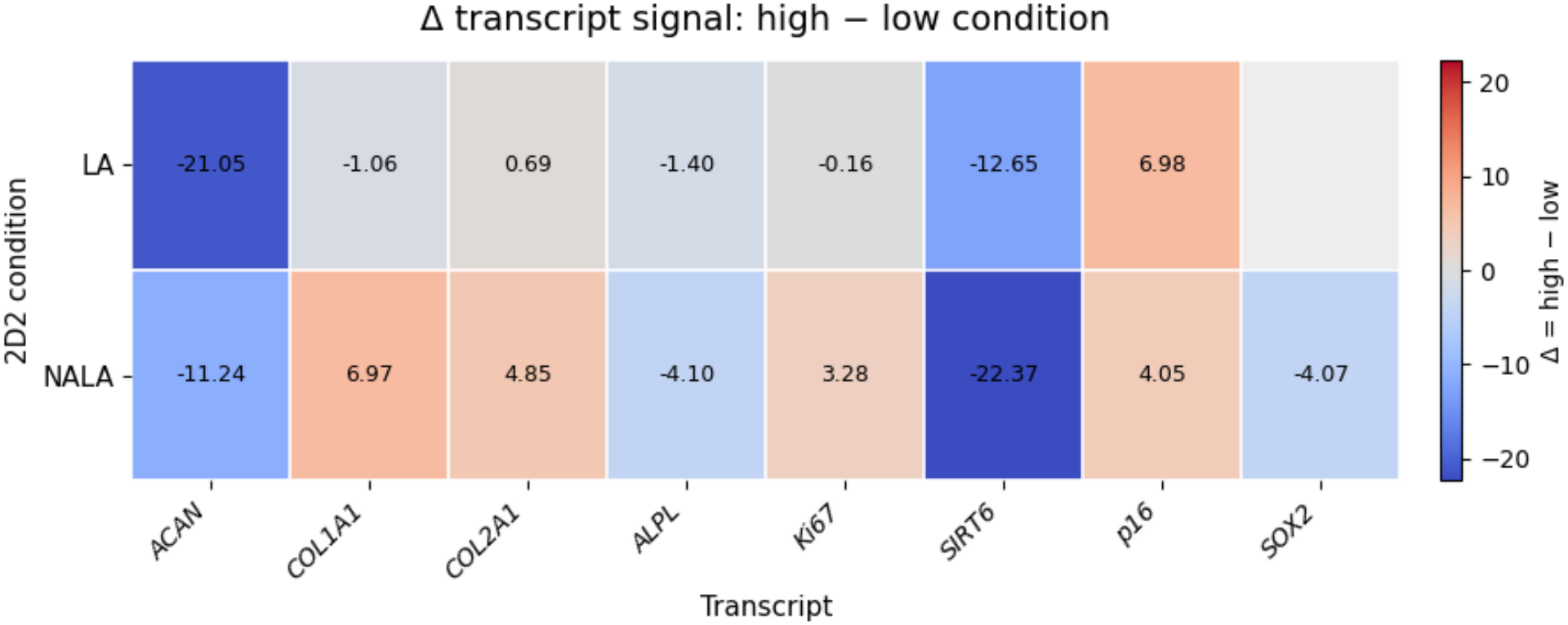
Heatmap illustration Δ transcript signal (high LA − low LA) for the 2D2 cell line in a mechanistic comparison: Cells were either exposed to increased lactic acid (LA) or osmolarity and pH balanced lactate (NALA). All data was gathered from the same experiment. *ACAN* and *ALPL* continue to decrease under both conditions, unfortunately, the *SOX2* LA data was lost in the hybridization. Heatmaps were generated from Δ using Python code produced with assistance from ChatGPT (OpenAI). Plot formatting and data representation were reviewed and verified by the authors.

Gaussian mixture modeling favored a two-component distribution for *SIRT6* at 2 mM LA (ΔBIC = 11.31), with estimated centers of 23.78 and 80.85. Hartigan’s dip test indicated departure from unimodality prior to multiple-testing correction (p = 0.0178); however, this did not remain statistically significant after Benjamini–Hochberg adjustment (adjusted p = 0.5343). Across all three experiments, none of the 104 examined single-cell transcript distributions exhibited statistically significant departure from unimodality following correction for multiple testing.

**Figure 9:**
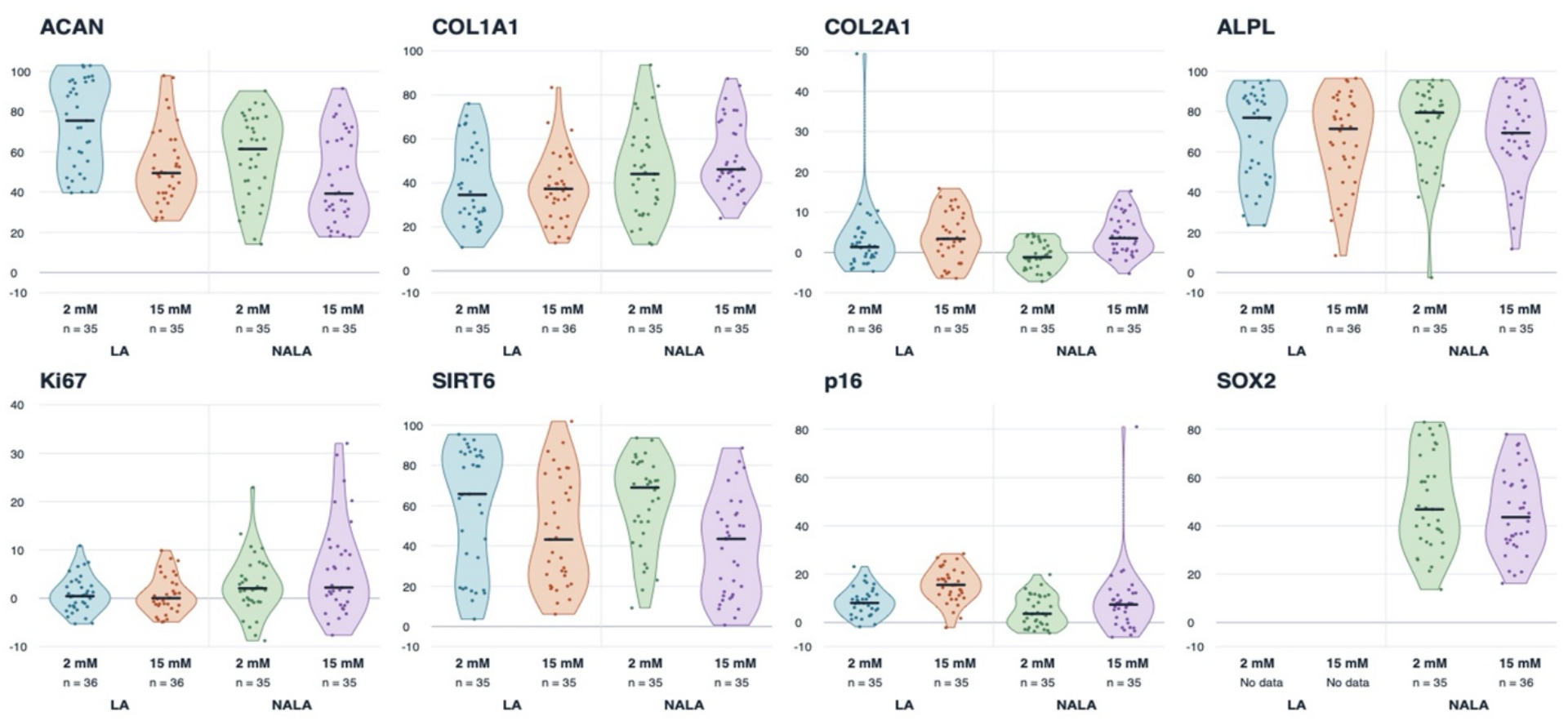
Effect of balanced osmolarity and pH on gene expression. Violin plots were generated from scRISH data using Python code produced with assistance from ChatGPT (OpenAI). Plot formatting and data representation were reviewed and verified by the authors. LA: lactic acid, NALA: lactate with balanced osmolarity and physiological pH.

### General considerations about the approach

The need for a practicable 3D culture system that minimizes confounding effects of serum-derived factors on NP cell phenotypes, while permitting transcript analysis at single-cell resolution, is clear and we provide one such approach. However, several aspects must be considered: (1) The analysis of ∼35 cells per cell line, condition and transcript with scRISH is labor intense and time consuming, though unlike bulk-RNA analysis, it provides both single cell resolution and cell population average data. (2) Donor variability is common in studies using humans and large-animals and a sample size of n=3 biological replicates is of low statistical power. However, single-cell distributions, multiple transcript targets, repeated culture experiments, independently established cell populations, and a targeted LA versus NALA comparison provide complementary layers of evidence, although they cannot substitute for additional independent biological donors. (3) Lactate biology in the disc is context dependent. High lactic acid can drive senescence and oxidative stress, while lactate transport and metabolism may also participate in physiological disc homeostasis. Lactate is increasingly recognized as more than a metabolic waste product. NP cells have elaborate pH-regulating mechanisms since low pH can impair matrix synthesis and glucose metabolism [69, 70]. Biological effects are likely due to a combination of lactate concentration, pH effects and downstream signaling events, which our data supports. (4) The concept of epigenetic remodeling through lactylation is supported by the NP lactylome identified in 2024 and recent work on histone and protein lactylation [36, 71, 72]. Lactic acid was also shown to affect NP cells through Akt signaling and oxidative stress independently of a demonstrated lactylation mechanism [37]. Our observations raise the hypothesis that lactate-associated changes in NP cell state may in parts be mediated, by epigenetic modifications in response to altered intracellular lactate concentrations.

However, neither lysine lactylation nor other epigenetic modifications were directly assessed in the present study. Further investigation is required to establish whether such mechanisms contribute to the observed changes in transcript levels.

## CONCLUSION

Our serum-free 3D agarose culture and scRISH analysis indicated that elevated lactic acid was associated with consistently reduced *ALPL* and *ACAN* and increased *SOX2* transcript levels across the available independent donor and repeated-culture experiments, whereas several stress-, senescence-, and differentiation-associated transcripts showed substantial donor- and experiment-dependent variability.

## ACKNOWLEDGEMENTS

We are grateful to Katherine Murphy, Sina Lufkin, Natalie Romano, James Sullivan and Caroline Kloc for their contributions to developing a strategy and protocol to analyze NP cells in 3D culture for various markers. We are grateful to Tritown Meat Packing (Brasher Falls, NY), Willard and Sons (Heuvelton, NY, USA) and Woodcrest Dairy (Lisbon, NY) for providing us with bovine specimens.

