## Supplementary Files for "Serum-Free 3D Culture and Single-Cell Analysis Platform Reveals Lactic Acid Driven Cell State Changes in Nucleus Pulposus Cells"

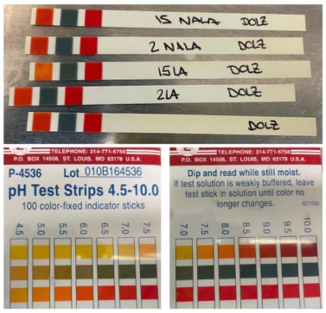

**Supplementary Figure 1:** pH strip images. LA: Lactic acid, NALA: Sodium lactate balanced for osmolarity and pH.

A

| *Acan* | | | |
| --- | --- | --- | --- |
| 14d | | | |
| 2LA | 15LA | 2NALA | 15NALA |
| 0.89 | 0.89 | 0.83 | 0.82 |

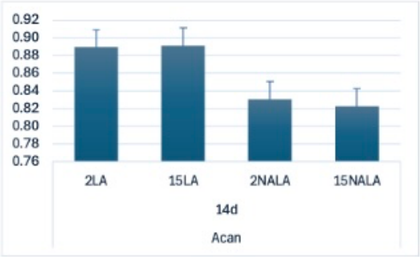

| *Col1a1* | | | |
| --- | --- | --- | --- |
| 14d | | | |
| 2LA | 15La | 2NALA | 15NALA |
| 0.76 | 0.75 | 0.74 | 0.78 |

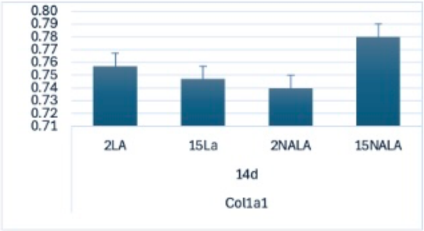

B

| B2M | | | |
| --- | --- | --- | --- |
| 14d | | | |
| 2LA | 15LA | 2NALA | 15NALA |
| 126.7 | 127.4 | 127.8 | 124.4 |

**Supplementary Figure 2:** qRT-PCR. A) *Acan* and *Col1a1* results. B) raw values for *B2M.*

**Supplementary Table S1: Experiment 1** – three donors (H11, TT39, 2D2) - scRNA data after ImageJ analysis and normalization. Blue cells at the bottom reflect the average.

| **2D2** | | | | | | | | | |
|---|---|---|---|---|---|---|---|---|---|
| *ACAN*<br>2LA | *ACAN*<br>15LA | *ALPL*<br>2LA | *ALPL*<br>15LA | *SOX2*<br>2LA | *SOX2*<br>15LA | *SIRT6*<br>2LA | *SIRT6*<br>15LA | *P16*<br>2LA | *P16*<br>15LA |
| 40.76 | 36.34 | 75.64 | 87.52 | 64.34 | 108.84 | 68.51 | 63.29 | 120.25 | 73.75 |
| 56.96 | 52.53 | 55.71 | 76.36 | 60.74 | 82.19 | 79.41 | 62.57 | 108.83 | 74.77 |
| 51.17 | 46.75 | 58.44 | 71.40 | 59.12 | 87.24 | 59.15 | 91.47 | 122.99 | 47.59 |
| 53.46 | 49.03 | 35.38 | 59.74 | 96.86 | 71.24 | 76.10 | 76.96 | 118.10 | 65.64 |
| 43.37 | 38.94 | 31.42 | 69.92 | 90.52 | 100.27 | 86.12 | 83.88 | 117.70 | 87.36 |
| 45.74 | 41.31 | 39.01 | 30.16 | 93.51 | 43.66 | 75.04 | 65.17 | 117.90 | 84.60 |
| 53.76 | 49.33 | 84.94 | 51.18 | 84.29 | 65.12 | 64.74 | 85.39 | 113.72 | 43.52 |
| 49.06 | 44.63 | 42.78 | 51.67 | 82.42 | 98.07 | 77.19 | 81.12 | 124.56 | 74.35 |
| 42.38 | 37.95 | 35.10 | 29.71 | 92.13 | 72.23 | 74.72 | 97.11 | 127.42 | 60.54 |
| 36.89 | 32.47 | 65.99 | 26.68 | 76.67 | 93.44 | 82.62 | 77.29 | 125.73 | 98.22 |
| 68.30 | 63.88 | 36.11 | 25.32 | 88.69 | 98.61 | 84.27 | 96.69 | 126.23 | 74.89 |
| 56.18 | 51.75 | 17.84 | 28.54 | 86.15 | 49.91 | 72.41 | 81.08 | 129.88 | 72.18 |
| 26.54 | 22.11 | 33.72 | 28.62 | 103.70 | 84.54 | 66.71 | 70.39 | 129.72 | 75.53 |
| 43.66 | 39.23 | 47.64 | 28.79 | 59.63 | 88.55 | 89.04 | 94.96 | 128.34 | 62.62 |
| 49.35 | 44.93 | 37.74 | 29.57 | 74.90 | 54.42 | 86.40 | 82.61 | 128.10 | 83.46 |
| 46.06 | 41.63 | 68.99 | 33.54 | 60.02 | 45.72 | 72.44 | 51.63 | 127.56 | 77.77 |
| 27.20 | 22.77 | 37.70 | 44.66 | 89.32 | 75.97 | 76.91 | 88.59 | 134.59 | 85.47 |
| 47.33 | 42.91 | 69.91 | 88.29 | 86.13 | 98.76 | 89.30 | 56.93 | 129.36 | 49.42 |
| 27.69 | 23.26 | 26.47 | 13.63 | 86.69 | 85.21 | 72.08 | 94.52 | 130.70 | 61.04 |
| 48.57 | 44.14 | 26.99 | 29.93 | 94.16 | 81.75 | 99.89 | 68.66 | 129.68 | 60.10 |
| 28.31 | 23.88 | 29.27 | 17.73 | 79.20 | 90.27 | 77.47 | 82.33 | 131.03 | 93.30 |
| 27.96 | 23.53 | 17.23 | 28.09 | 66.27 | 74.93 | 85.14 | 80.84 | 120.11 | 101.01 |
| 25.62 | 21.19 | 37.87 | 25.35 | 71.84 | 90.91 | 46.79 | 81.14 | 122.24 | 86.93 |
| 54.73 | 50.30 | 14.70 | 19.90 | 80.60 | 46.46 | 56.67 | 84.46 | 124.20 | 62.44 |
| 51.77 | 47.35 | 15.96 | 18.72 | 55.81 | 85.71 | 85.43 | 69.48 | 121.59 | 80.36 |
| 23.09 | 18.66 | 33.28 | 17.67 | 48.83 | 89.13 | 77.77 | 88.34 | 122.17 | 73.60 |
| 35.97 | 31.54 | 27.55 | 40.87 | 80.77 | 97.72 | 73.47 | 96.93 | 117.37 | 76.01 |
| 9.21 | 4.78 | 80.95 | 24.22 | 32.51 | 78.18 | 75.00 | 77.66 | 118.54 | 90.34 |
| 38.33 | 33.90 | 69.83 | 26.80 | 81.52 | 77.21 | 78.21 | 92.22 | 121.65 | 77.65 |
| 40.07 | 35.64 | 9.60 | 32.92 | 89.65 | 45.88 | 82.26 | 94.36 | 119.93 | 71.48 |
| 38.96 | 34.53 | 30.81 | 38.87 | 43.13 | 70.71 | 66.64 | 82.18 | 116.21 | 50.11 |
| 21.85 | 17.42 | 60.46 | 23.58 | 75.73 | 76.79 | 67.93 | 60.73 | 121.49 | 42.72 |
| 38.27 | 33.84 | 77.37 | 45.98 | 43.87 | 90.24 | 68.19 | 95.39 | 120.77 | 48.03 |
| 28.72 | 24.29 | 36.77 | 47.61 | 87.36 | 85.26 | 55.70 | 73.89 | 118.75 | 56.46 |
| 38.23 | 33.80 | 71.81 | 41.72 | 86.68 | 93.06 | 67.07 | 76.15 | 123.70 | 37.53 |
| 45.44 | 41.01 | 44.03 | 63.40 | 71.59 | 84.99 | 74.76 | 80.18 | 123.17 | 29.46 |
| 40.58 | 36.15 | | 39.41 | 75.70 | 79.53 | | | | 69.17 |
| **H11** | | | | | | | | | |
| *ACAN*<br>2LA | *ACAN*<br>15LA | *ALPL*<br>2LA | *ALPL*<br>15LA | *SOX2*<br>2LA | *SOX2*<br>15LA | *SIRT6*<br>2LA | *SIRT6*<br>15LA | *P16*<br>2LA | *P16*<br>15LA |
| 77.71 | 42.90 | 91.34 | 42.75 | 57.15 | 85.50 | 101.56 | 89.80 | 111.62 | 106.62 |
| 60.97 | 57.54 | 76.96 | 49.59 | 60.40 | 77.87 | 77.44 | 90.20 | 110.36 | 105.35 |
| 73.63 | 61.05 | 87.89 | 46.79 | 92.00 | 100.86 | 79.46 | 92.97 | 107.86 | 102.85 |
| 64.66 | 59.55 | 55.50 | 37.26 | 35.62 | 99.34 | 66.51 | 102.18 | 109.39 | 104.39 |
| 29.92 | 51.24 | 82.63 | 61.67 | 42.66 | 58.70 | 78.23 | 87.77 | 112.75 | 107.74 |
| 35.10 | 58.08 | 84.72 | 79.68 | 82.21 | 85.20 | 80.57 | 71.29 | 114.67 | 109.67 |

| | | | | | | | | | |
|---|---|---|---|---|---|---|---|---|---|
| 54.25 | 79.67 | 96.69 | 58.74 | 100.76 | 49.60 | 72.54 | 81.56 | 103.56 | 98.56 |
| 29.43 | 57.04 | 80.54 | 67.98 | 97.06 | 96.64 | 82.31 | 131.92 | 103.58 | 98.57 |
| 39.96 | 85.81 | 74.58 | 76.69 | 93.20 | 86.13 | 88.05 | 115.27 | 114.23 | 109.22 |
| 32.01 | 71.84 | 60.58 | 45.94 | 91.93 | 97.63 | 97.92 | 104.49 | 121.53 | 116.53 |
| 22.91 | 49.72 | 62.09 | 54.63 | 53.16 | 84.27 | 86.32 | 106.19 | 114.47 | 109.46 |
| 22.23 | 64.54 | 57.35 | 98.58 | 79.15 | 82.89 | 101.85 | 73.07 | 121.27 | 116.26 |
| 35.64 | 47.60 | 102.22 | 92.65 | 74.66 | 43.58 | 84.12 | 58.06 | 112.02 | 107.02 |
| 38.39 | 88.68 | 101.65 | 69.42 | 84.55 | 93.60 | 96.33 | 56.34 | 114.11 | 109.11 |
| 26.73 | 50.86 | 61.99 | 91.12 | 74.08 | 70.22 | 93.52 | 42.40 | 113.86 | 108.86 |
| 25.01 | 48.95 | 50.38 | 73.60 | 79.78 | 84.95 | 84.45 | 52.84 | 121.95 | 116.94 |
| 43.75 | 57.55 | 55.57 | 77.79 | 92.13 | 31.06 | 93.08 | 41.98 | 121.98 | 116.98 |
| 85.12 | 32.65 | 66.72 | 74.92 | 61.89 | 50.95 | 72.04 | 54.38 | 107.70 | 102.69 |
| 53.64 | 33.94 | 64.54 | 99.27 | 67.03 | 93.57 | 81.73 | 54.45 | 112.46 | 107.46 |
| 68.71 | 35.36 | 94.25 | 72.58 | 86.63 | 83.75 | 78.32 | 41.48 | 110.91 | 105.91 |
| 87.42 | 64.62 | 94.94 | 68.77 | 94.12 | 75.26 | 95.73 | 50.92 | 110.68 | 105.67 |
| 88.32 | 77.13 | 95.10 | 102.79 | 98.04 | 95.02 | 91.27 | 54.75 | 108.94 | 103.94 |
| 78.39 | 58.05 | 82.86 | 91.07 | 95.23 | 83.34 | 81.73 | 50.22 | 109.81 | 104.80 |
| 70.66 | 47.37 | 102.61 | 106.64 | 78.95 | 83.01 | 86.22 | 51.22 | 112.54 | 107.53 |
| 69.96 | 76.20 | 81.42 | 93.34 | 82.42 | 73.53 | 83.31 | 61.32 | 114.43 | 109.42 |
| 38.56 | 75.61 | 107.72 | 89.78 | 68.08 | 71.57 | 99.10 | 64.82 | 117.09 | 112.09 |
| 58.74 | 75.25 | 105.67 | 98.31 | 76.07 | 55.27 | 89.32 | 45.79 | 111.54 | 106.53 |
| 83.39 | 26.63 | 92.65 | 95.53 | 93.09 | 96.33 | 103.48 | 38.99 | 122.87 | 117.87 |
| 92.25 | 53.94 | 55.41 | 96.43 | 57.26 | 80.40 | 96.27 | 59.81 | 117.69 | 112.69 |
| 77.41 | 47.08 | 86.89 | 64.84 | 85.44 | 76.51 | 78.64 | 54.95 | 122.50 | 117.49 |
| 88.61 | 39.68 | 59.16 | 69.49 | 78.13 | 95.32 | 80.26 | 38.13 | 122.26 | 117.25 |
| 70.77 | 48.51 | 89.42 | 100.74 | 77.37 | 84.48 | 89.90 | 59.01 | 117.66 | 112.66 |
| 22.35 | 55.21 | 92.10 | 69.76 | 92.63 | 89.69 | 96.40 | 60.55 | 130.52 | 125.52 |
| 84.74 | 57.01 | 102.36 | 72.43 | 44.27 | 77.74 | 60.46 | 57.29 | 119.31 | 114.31 |
| 75.37 | 27.84 | 102.32 | 57.82 | 43.66 | 71.38 | 70.78 | 55.52 | 120.72 | 115.71 |
| 65.32 | 56.13 | 81.68 | 75.70 | 76.31 | 79.00 | 85.69 | 67.20 | 114.82 | 109.82 |
| 57.56 | | | | | | | | | |
| **TT39** | | | | | | | | | |
| *ACAN*<br>2LA | *ACAN*<br>15LA | *ALPL*<br>2LA | *ALPL*<br>15LA | *SOX2*<br>2LA | *SOX2*<br>15LA | *SIRT6*<br>2LA | *SIRT6*<br>15LA | *P16*<br>2LA | *P16*<br>15LA |
| 76.08 | 57.80 | 97.50 | 96.95 | 85.76 | 102.92 | 93.52 | 58.15 | 91.71 | 79.11 |
| 54.02 | 49.64 | 79.65 | 97.83 | 101.61 | 105.95 | 76.44 | 84.82 | 77.70 | 56.12 |
| 55.90 | 54.77 | 104.31 | 89.35 | 91.62 | 72.76 | 79.06 | 70.26 | 94.35 | 80.59 |
| 58.13 | 51.40 | 90.60 | 89.64 | 96.54 | 58.38 | 97.82 | 69.78 | 91.68 | 90.95 |
| 71.51 | 79.91 | 101.25 | 100.59 | 67.26 | 90.69 | 96.89 | 85.62 | 95.84 | 97.13 |
| 71.12 | 54.91 | 88.97 | 84.48 | 74.03 | 59.79 | 83.30 | 55.46 | 88.38 | 79.30 |
| 66.34 | 91.14 | 94.10 | 68.31 | 58.40 | 89.92 | 101.92 | 99.83 | 95.29 | 92.83 |
| 87.43 | 59.42 | 81.34 | 88.57 | 47.62 | 87.51 | 81.61 | 57.65 | 85.90 | 95.11 |
| 53.57 | 54.75 | 90.04 | 97.93 | 55.83 | 65.36 | 99.22 | 94.82 | 75.79 | 80.30 |
| 69.51 | 68.05 | 95.28 | 91.94 | 37.96 | 62.66 | 102.19 | 57.11 | 64.83 | 86.89 |
| 56.39 | 61.30 | 102.51 | 91.33 | 40.19 | 102.28 | 77.87 | 89.60 | 96.17 | 97.17 |
| 86.39 | 78.06 | 102.74 | 35.49 | 43.40 | 91.45 | 96.67 | 90.69 | 97.73 | 38.55 |
| 77.67 | 89.85 | 96.00 | 71.70 | 34.33 | 60.96 | 99.47 | 90.18 | 80.55 | 55.61 |
| 81.97 | 47.80 | 90.83 | 93.58 | 61.45 | 67.73 | 93.76 | 97.68 | 68.31 | 91.95 |
| 50.60 | 94.25 | 89.61 | 75.27 | 65.60 | 80.59 | 87.82 | 98.63 | 97.05 | 53.40 |
| 89.79 | 66.13 | 68.23 | 96.07 | 46.73 | 71.98 | 91.31 | 77.54 | 92.15 | 55.60 |
| 90.76 | 82.33 | 97.16 | 96.16 | 71.55 | 67.88 | 77.64 | 62.99 | 93.51 | 88.47 |
| 68.07 | 70.43 | 98.59 | 57.67 | 68.36 | 88.28 | 95.00 | 105.80 | 88.96 | 75.71 |
| 74.18 | 63.96 | 95.74 | 92.15 | 52.44 | 75.23 | 93.94 | 99.36 | 69.72 | 84.31 |
| 52.83 | 54.67 | 90.59 | 54.20 | 42.09 | 65.44 | 95.47 | 101.34 | 84.64 | 99.94 |

| | | | | | | | | | |
|---|---|---|---|---|---|---|---|---|---|
| 69.18 | 66.86 | 88.75 | 102.68 | 78.11 | 49.58 | 74.72 | 70.60 | 98.87 | 89.87 |
| 81.20 | 82.00 | 108.84 | 90.81 | 75.94 | 88.07 | 89.83 | 83.35 | 88.60 | 30.52 |
| 57.42 | 78.96 | 109.26 | 98.42 | 76.26 | 76.83 | 75.51 | 88.60 | 87.35 | 95.48 |
| 92.77 | 78.68 | 105.19 | 98.61 | 79.06 | 86.45 | 91.43 | 97.81 | 65.10 | 82.85 |
| 86.07 | 81.90 | 105.99 | 99.55 | 83.35 | 80.64 | 81.77 | 94.10 | 86.81 | 86.56 |
| 65.22 | 71.06 | 73.70 | 61.02 | 47.97 | 98.31 | 90.25 | 91.77 | 85.23 | 87.32 |
| 73.41 | 79.56 | 109.25 | 103.47 | 58.92 | 87.42 | 96.43 | 97.27 | 93.92 | 79.47 |
| 82.38 | 81.33 | 103.97 | 95.43 | 61.31 | 90.79 | 74.10 | 100.50 | 90.06 | 95.07 |
| 88.83 | 52.89 | 79.02 | 74.68 | 63.30 | 93.33 | 72.24 | 103.64 | 100.80 | 97.52 |
| 77.07 | 65.21 | 103.90 | 48.94 | 65.26 | 87.78 | 88.21 | 103.68 | 83.66 | 81.96 |
| 53.68 | 97.08 | 102.75 | 77.53 | 62.92 | 85.27 | 55.93 | 81.26 | 101.61 | 76.95 |
| 58.93 | 77.68 | 102.72 | 88.29 | 86.03 | 98.02 | 74.84 | 89.27 | 101.81 | 93.81 |
| 94.11 | 78.83 | 103.79 | 71.12 | 51.64 | 85.04 | 99.70 | 92.88 | 96.78 | 97.52 |
| 61.03 | 74.53 | 92.70 | 99.66 | 51.84 | 99.43 | 92.85 | 93.69 | 84.81 | 76.43 |
| 89.54 | 57.80 | 98.79 | 101.10 | 36.96 | 49.65 | 81.91 | 100.60 | 58.28 | 86.27 |
| 72.09 | 70.14 | 95.53 | 85.16 | 63.48 | 80.70 | 87.45 | 86.75 | 87.26 | 81.05 |

**Supplementary Table S2: Experiment 2** – two cell lines from autologous donor (2D2, 2B2) – scRNA data. Blue cells at the bottom reflect the average.

| 2D2 | | | | | | | | | | | | | | | | | | | | | |
|---|---|---|---|---|---|---|---|---|---|---|---|---|---|---|---|---|---|---|---|---|---|
| *ALPL* | | *SOX9* | | *SIRT6* | | *SIRT1* | | *SOX2* | | *NGF* | | *DLX1* | | *GFAP* | | *BDNF* | | *NES* | | *SIRT1** | |
| 0mM LA | 20mM LA | 0mM LA | 20mM LA | 0mM LA | 20mM LA | 0mM LA | 20mM LA | 0mM LA | 20mM LA | 0mM LA | 20mM LA | 0mM LA | 20mM LA | 0mM LA | 20mM LA | 0mM LA | 20mM LA | 0mM LA | 20mM LA | 0mM LA | 20mM LA |
| 77.36 | 49.49 | 25.13 | 29.98 | 5.48 | 65.58 | -3.95 | -1.20 | 4.35 | 6.23 | 44.70 | 34.77 | 37.70 | 34.07 | -2.86 | -1.54 | 11.54 | 11.21 | -5.00 | 10.36 | 14.32 | 16.88 |
| 51.31 | 52.15 | 42.44 | 47.11 | 18.04 | 42.02 | -3.44 | 0.76 | 20.66 | 15.44 | 27.53 | 26.64 | 8.67 | 47.19 | -3.70 | 2.59 | 8.01 | -6.78 | -6.76 | 11.19 | 16.13 | 7.43 |
| 43.83 | 39.66 | 38.33 | 76.88 | 10.55 | 62.57 | -1.82 | -1.43 | 23.99 | 17.43 | 38.85 | 26.93 | 35.52 | 25.59 | -7.04 | 5.95 | 1.58 | 7.67 | -6.65 | 1.15 | 7.73 | 3.81 |
| 46.70 | 45.11 | 28.55 | 43.60 | 19.06 | 39.11 | -0.91 | -1.50 | 2.89 | 24.14 | 28.64 | 50.19 | 17.90 | 31.59 | -0.34 | 6.12 | 4.66 | -2.56 | -6.44 | 24.04 | 3.08 | 7.61 |
| 28.13 | 44.19 | 63.44 | 67.25 | 18.89 | 70.59 | 0.30 | -0.52 | 1.91 | 16.00 | 34.98 | 34.30 | 23.27 | 28.50 | 3.71 | 10.17 | -6.04 | 11.41 | -2.25 | 6.85 | 5.59 | 19.60 |
| 60.61 | 41.29 | 18.32 | 47.07 | 29.91 | 53.97 | -3.03 | -1.09 | 4.05 | 16.56 | 35.19 | 24.09 | 21.99 | 31.05 | -2.20 | 3.90 | 14.69 | 1.60 | -7.18 | 11.69 | 5.70 | 21.34 |
| 45.65 | 36.63 | 15.78 | 46.69 | 8.55 | 45.39 | 0.31 | -0.18 | 6.78 | 15.20 | 45.07 | 4.67 | 32.88 | 56.85 | -4.98 | 17.07 | -3.47 | 2.59 | -8.55 | 19.47 | 4.11 | 22.73 |
| 67.31 | 39.50 | 11.16 | 75.44 | 6.94 | 19.26 | 0.94 | -1.70 | 4.21 | 10.63 | 30.13 | 25.50 | 19.44 | 48.40 | 3.74 | -1.87 | 8.24 | 8.44 | -7.27 | 7.17 | 14.48 | 15.82 |
| 77.27 | 38.70 | 24.01 | 25.00 | 5.25 | 21.92 | 1.07 | -0.46 | 9.14 | -6.65 | 30.87 | 33.44 | 11.28 | 30.52 | -7.93 | 9.55 | -1.90 | -8.27 | -7.37 | 10.63 | -0.27 | 17.87 |
| 32.07 | 40.08 | 46.52 | 42.28 | 30.13 | 9.16 | -3.73 | 1.56 | -3.17 | 11.30 | 38.41 | 20.86 | 33.34 | 8.50 | 7.70 | -0.51 | -1.55 | 11.06 | -10.07 | 18.29 | -0.33 | 25.57 |
| 28.60 | 55.87 | 16.82 | 30.60 | 21.98 | 45.13 | -0.26 | 7.79 | 9.31 | -5.19 | 1.95 | 39.93 | 8.65 | 28.06 | -7.22 | 2.01 | 0.06 | 2.23 | -3.67 | 7.82 | 2.09 | 26.23 |
| 70.33 | 40.68 | 79.51 | 17.02 | -0.21 | 33.86 | 0.14 | 7.60 | 4.72 | 14.59 | 32.03 | 26.59 | 7.38 | 31.77 | -8.77 | 1.53 | -7.59 | -1.06 | -5.59 | 8.58 | 5.63 | -0.78 |
| 97.88 | 38.17 | 18.32 | 29.11 | 11.22 | 30.71 | 0.11 | -1.73 | 0.75 | -4.23 | 37.43 | 24.57 | 27.05 | 37.09 | -4.67 | 5.40 | -2.85 | 12.80 | -5.65 | 19.27 | 4.74 | 19.30 |
| 57.10 | 16.70 | 68.80 | 11.78 | 26.29 | 37.96 | 0.12 | 0.31 | -0.46 | 16.89 | 49.19 | 14.53 | 16.64 | 37.78 | -12.24 | 0.31 | 15.10 | 3.98 | -7.23 | 17.30 | 3.88 | 22.14 |
| 58.53 | 31.86 | 52.39 | 18.31 | 5.13 | 19.26 | 1.45 | 2.24 | 1.12 | 9.53 | 25.06 | 20.11 | 28.46 | 42.42 | -10.23 | 1.18 | 13.46 | -11.20 | -7.46 | 12.71 | -2.31 | 22.04 |
| 45.54 | 33.10 | 33.86 | 46.82 | -2.48 | 58.81 | 0.31 | -1.43 | -1.43 | 4.25 | 38.15 | 14.12 | 13.16 | 37.94 | -0.94 | 2.12 | -6.28 | 6.58 | -4.81 | 1.19 | -0.19 | 2.55 |
| 62.93 | 44.18 | 48.11 | 65.11 | 10.85 | 34.65 | -3.76 | 0.87 | 20.54 | 5.86 | 39.02 | 17.83 | 7.86 | 17.02 | -5.48 | 13.19 | -8.92 | 11.02 | -6.56 | 12.34 | -4.55 | 6.15 |
| 81.65 | 34.29 | 13.38 | 15.04 | 27.33 | 21.59 | -5.52 | -1.13 | 9.55 | -2.42 | 52.84 | 49.82 | 26.48 | 23.71 | 1.82 | 3.54 | 20.62 | 7.94 | -5.72 | 10.49 | -1.89 | 12.90 |
| 87.23 | 41.10 | 11.01 | 80.86 | 54.20 | 57.01 | -3.16 | -2.88 | 8.55 | 15.42 | 3.72 | 23.86 | 11.83 | 42.59 | -3.06 | -6.81 | -6.59 | 5.64 | -6.47 | 24.53 | 2.36 | 12.59 |
| 64.80 | 34.20 | 27.09 | 65.35 | 43.25 | 18.46 | -2.81 | 1.83 | 4.13 | 5.32 | 28.51 | 11.45 | 30.67 | 24.02 | -1.53 | 4.43 | 8.52 | 14.94 | -7.69 | 11.71 | -0.25 | 4.51 |
| 29.08 | 27.78 | 19.68 | 14.23 | 13.59 | 45.23 | -0.98 | 1.71 | 15.61 | 1.17 | 14.99 | 35.28 | 19.79 | 26.45 | -1.48 | -1.29 | 14.70 | -7.46 | -3.87 | 17.85 | -1.31 | 21.02 |
| 36.71 | 48.10 | 7.16 | 17.67 | 9.68 | 54.10 | -2.08 | -1.22 | -3.30 | 6.32 | 17.71 | 12.44 | 33.96 | 43.21 | -7.76 | -0.84 | 0.49 | -4.12 | -8.86 | 9.21 | 14.78 | 15.85 |
| 52.01 | 35.85 | 9.93 | 94.24 | 50.99 | 13.27 | 0.29 | 1.68 | 1.90 | 6.27 | 26.34 | 40.83 | 70.21 | 31.24 | 2.43 | 2.01 | -4.35 | 5.90 | -4.94 | 14.80 | 10.75 | 17.80 |
| 45.37 | 41.24 | 24.58 | 66.71 | 48.46 | 16.56 | 0.52 | 1.47 | -2.38 | -5.44 | 30.35 | 57.09 | 26.56 | 36.24 | -3.74 | 2.44 | 6.05 | -11.37 | -8.65 | 24.39 | 14.11 | 10.19 |
| 68.53 | 7.49 | 19.72 | 79.34 | 28.18 | 22.66 | -3.08 | 1.18 | -1.25 | 29.62 | 16.03 | 3.93 | 65.21 | 15.47 | -4.87 | 1.98 | 0.59 | -4.05 | -7.81 | 26.42 | -0.26 | 2.58 |
| 50.63 | 16.38 | 24.40 | 66.74 | 28.87 | 34.32 | 1.02 | 1.59 | 3.95 | 30.85 | 8.96 | 13.56 | 23.37 | 16.39 | 0.25 | 5.55 | 18.42 | -0.51 | -8.30 | 15.61 | -0.80 | -3.49 |
| 66.20 | 20.41 | 14.46 | 63.51 | 10.31 | 30.45 | 3.09 | 0.89 | 14.13 | 42.81 | 16.33 | 21.55 | 18.78 | 10.28 | 7.00 | 9.89 | -0.07 | -1.85 | -10.57 | 8.01 | 8.47 | 13.83 |
| 18.99 | 14.24 | 86.09 | 77.99 | 48.74 | 9.28 | -1.54 | 10.45 | 9.18 | 26.80 | 45.80 | 13.49 | 47.79 | 32.77 | -4.97 | 11.70 | 3.28 | 7.76 | -6.72 | 9.69 | 15.25 | 13.51 |
| 57.42 | 31.30 | 82.99 | 38.98 | 44.22 | 16.27 | 0.37 | 1.40 | 22.44 | 42.48 | 47.51 | 56.52 | 23.73 | 10.06 | 8.98 | -2.20 | 2.96 | 2.42 | | -1.29 | 11.97 | 20.06 |
| 46.09 | 42.46 | 35.39 | 58.97 | 51.53 | 28.33 | 5.86 | -1.68 | 5.70 | 26.81 | 11.36 | 36.56 | 32.96 | 24.88 | -5.24 | 5.86 | -2.48 | 1.56 | | 2.30 | 3.88 | 16.30 |
| 14.10 | 30.35 | 33.58 | 31.04 | 31.30 | 43.48 | -0.81 | 8.48 | 19.86 | 13.13 | 29.92 | 13.18 | 26.08 | 30.39 | -6.47 | 9.75 | 3.36 | 2.58 | | 6.20 | 13.08 | 13.22 |
| 53.87 | 10.44 | 33.58 | 54.54 | 23.10 | 24.19 | | 1.09 | 7.28 | | | 44.31 | | | -1.00 | -1.23 | | | | 13.81 | 5.99 | 13.78 |
| | 35.09 | | 48.29 | | 35.16 | | | 13.64 | | | 27.28 | | | -4.78 | 5.04 | | | | 12.31 | 5.50 | |
| | | | | | | | | 16.32 | | | | | | -2.66 | 6.66 | | | | | | |
| | | | | | | | | 7.49 | | | | | | | 11.79 | | | | | | |
| | | | | | | | | | | | | | | | 23.39 | | | | | | |
| | | | | | | | | | | | | | | | 8.82 | | | | | | |
| | | | | | | | | | | | | | | | 16.74 | | | | | | |
| | | | | | | | | | | | | | | | 1.52 | | | | | | |
| | | | | | | | | | | | | | | | 10.78 | | | | | | |
| | | | | | | | | | | | | | | | 21.71 | | | | | | |
| | | | | | | | | | | | | | | | 5.57 | | | | | | |

| 2B2 | | | | | | | | | | | | | | | | | | | | | |
|---|---|---|---|---|---|---|---|---|---|---|---|---|---|---|---|---|---|---|---|---|---|
| *ALPL* | | *SOX9* | | *SIRT6* | | *SIRT1* | | *SOX2* | | *NGF* | | *DLX1* | | *GFAP* | | *BDNF* | | *NES* | | *SIRT1** | |
| 0mMLA | 20mMLA | 0mMLA | 20mMLA | 0mMLA | 20mMLA | 0mMLA | 20mMLA | 0mMLA | 20mMLA | 0mMLA | 20mMLA | 0mMLA | 20mMLA | 0mMLA | 20mMLA | 0mMLA | 20mMLA | 0mMLA | 20mMLA | 0mMLA | 20mMLA |
| 43.44 | 33.90 | 69.02 | 64.05 | 83.23 | 44.33 | 0.42 | 2.04 | 12.58 | 8.95 | 39.95 | 20.72 | 1.81 | 22.40 | 12.10 | 12.46 | -5.28 | 7.30 | 33.92 | 11.20 | 1.80 | 18.01 |
| 37.71 | 74.12 | 66.73 | 42.87 | 68.44 | 22.48 | 0.24 | 4.79 | 14.38 | 45.60 | 14.91 | 16.46 | -2.46 | 17.03 | 8.56 | -6.60 | -7.24 | 13.81 | 24.26 | 16.87 | -6.65 | 22.17 |
| 30.78 | 82.01 | 81.58 | 32.83 | 64.47 | 60.38 | 2.51 | 15.93 | 16.17 | 6.17 | 25.65 | 34.69 | 15.78 | 6.05 | 5.68 | 3.60 | -3.20 | 22.06 | 24.83 | 19.15 | -2.44 | 10.96 |
| 35.53 | 19.72 | 67.98 | 46.73 | 72.05 | 11.49 | 3.25 | 10.79 | 18.38 | 23.89 | 16.41 | 23.96 | 5.05 | 4.42 | 12.39 | 9.48 | 1.73 | 0.81 | 21.78 | 23.41 | -1.74 | 2.02 |
| 68.36 | 26.48 | 74.05 | 29.49 | 57.44 | 31.54 | 3.47 | 2.21 | 12.78 | 32.47 | 44.63 | 32.03 | 13.12 | 15.18 | 5.41 | 5.69 | -7.22 | 13.60 | 21.94 | 18.70 | 0.39 | 11.49 |
| 47.61 | 21.60 | 107.60 | 43.93 | 62.99 | 11.80 | 3.22 | 2.37 | 25.97 | 35.80 | 13.79 | 5.96 | -12.95 | 16.08 | 17.39 | 32.47 | 20.75 | 7.03 | 31.06 | 11.50 | 8.88 | 11.55 |
| 36.76 | 22.16 | 30.55 | 32.04 | 58.96 | 42.40 | 0.78 | 11.11 | 24.29 | 27.78 | 33.92 | 35.69 | 16.78 | 1.00 | 13.27 | 10.54 | 13.95 | 5.84 | 23.83 | 27.84 | 2.99 | 4.50 |
| 28.73 | 28.89 | 92.39 | 70.82 | 70.39 | 47.17 | 1.73 | -1.63 | 18.54 | 14.59 | 46.33 | 25.95 | 7.04 | 4.97 | 12.30 | 3.94 | 13.96 | 0.91 | 15.66 | 12.18 | 6.21 | 23.48 |
| 102.40 | 19.60 | 62.21 | 55.03 | 26.09 | 35.28 | -1.09 | 2.79 | 22.68 | 23.55 | 39.91 | 18.51 | -0.40 | 55.59 | 14.40 | 11.88 | 15.91 | 25.00 | 21.70 | 14.08 | 6.31 | 24.24 |
| 27.24 | 14.93 | 73.38 | 80.83 | 19.02 | 49.76 | -0.66 | 0.68 | 24.13 | 19.77 | 6.41 | 28.14 | 9.23 | 21.19 | 13.84 | 18.58 | 0.26 | 5.48 | 3.10 | 16.05 | -0.25 | 5.90 |
| 33.90 | 36.03 | 81.07 | 57.31 | 58.41 | 47.57 | 0.88 | -0.02 | 22.69 | 25.08 | 36.85 | 49.81 | 30.90 | 15.84 | 4.26 | 17.40 | 7.16 | -5.16 | 21.52 | 6.55 | 7.29 | 40.26 |
| 42.77 | 24.46 | 88.72 | 83.86 | 60.93 | 30.35 | 3.09 | -0.27 | -2.12 | 0.16 | 53.29 | -2.35 | -21.26 | 30.43 | 37.18 | -5.19 | 0.73 | 5.71 | 25.08 | 21.83 | -2.91 | 25.21 |
| 79.85 | 22.42 | 93.09 | 40.10 | 20.25 | 56.35 | 3.95 | 5.17 | -7.82 | 14.88 | 19.69 | 45.20 | 26.29 | 28.16 | 16.59 | 3.56 | 8.72 | 14.23 | 19.90 | 6.24 | -4.76 | 31.77 |
| 16.53 | 14.10 | 95.90 | 58.17 | 33.54 | 22.39 | 2.31 | 0.77 | 2.92 | 12.97 | 18.65 | 65.57 | 46.66 | 9.44 | 32.41 | 23.35 | 4.14 | 15.58 | 22.95 | 13.10 | 7.73 | 2.51 |
| 50.79 | 23.27 | 57.54 | 75.88 | 25.91 | 63.98 | 4.34 | 1.60 | -0.81 | 19.89 | 29.60 | 10.36 | -8.55 | 38.70 | 16.71 | 23.73 | 5.01 | 24.98 | 14.06 | 6.51 | 12.64 | -9.04 |
| 47.69 | 18.54 | 73.99 | 48.00 | 60.97 | 60.52 | -0.73 | 5.66 | 0.79 | 12.34 | 37.43 | 35.13 | 16.22 | 23.45 | 28.78 | 10.53 | -4.81 | 15.07 | 6.90 | 4.51 | 1.70 | 21.56 |
| 153.85 | 19.39 | 72.87 | 50.84 | 57.66 | 31.31 | 0.93 | -0.86 | 2.02 | 21.87 | 35.68 | 63.62 | 44.71 | 14.55 | 11.46 | 11.61 | 12.45 | 27.52 | 8.13 | 30.51 | 5.05 | -2.71 |
| 30.87 | 11.40 | 73.10 | 37.43 | 62.62 | 42.89 | 3.50 | 3.19 | 6.84 | 8.85 | 21.01 | 28.08 | 9.17 | 60.40 | -7.63 | -1.95 | 16.00 | 6.94 | -3.43 | -1.12 | 3.75 | 1.13 |
| 35.24 | 20.44 | 71.08 | 48.47 | 21.86 | 63.21 | 8.43 | -0.59 | 2.20 | 13.68 | 10.70 | 43.92 | 25.01 | 22.72 | 17.79 | 13.57 | 2.84 | 13.43 | 6.54 | 29.66 | 4.70 | 19.56 |
| 53.49 | 46.28 | 64.19 | 53.95 | 28.13 | 41.31 | -0.41 | -2.45 | 7.13 | 26.65 | 59.40 | 28.45 | 9.54 | 17.06 | 13.36 | 38.33 | 0.59 | 0.06 | 15.72 | 2.57 | 7.60 | 4.93 |
| 69.72 | 25.53 | 79.56 | 57.70 | 55.21 | 16.85 | 0.75 | 5.85 | 7.94 | 0.69 | 13.36 | 48.97 | 30.06 | 66.43 | 14.46 | 16.03 | -6.41 | -5.89 | 19.49 | 8.96 | 9.67 | -1.09 |
| 150.76 | 15.64 | 80.19 | 56.41 | 51.13 | 26.29 | 5.27 | 0.57 | -5.16 | 0.12 | 38.00 | 49.03 | 30.12 | 33.52 | 11.32 | 21.65 | -8.76 | 15.20 | -1.98 | 0.07 | -1.67 | 3.55 |
| 69.76 | 48.03 | 100.44 | 53.91 | 46.72 | 49.03 | 5.22 | 3.38 | 29.23 | -8.80 | 31.12 | 42.93 | 24.02 | 47.71 | 15.28 | 20.61 | 3.08 | 9.82 | 4.65 | -3.44 | 7.85 | 1.33 |
| 73.74 | 34.38 | 65.61 | 39.56 | 76.61 | 41.79 | 1.20 | 2.75 | -4.89 | 15.79 | 35.59 | 27.16 | 8.25 | 46.75 | 24.74 | 22.83 | 0.86 | 13.97 | -0.32 | 27.01 | 32.34 | 14.82 |
| 28.66 | 21.91 | 68.44 | 46.58 | 55.23 | 50.70 | 2.78 | 3.82 | 14.44 | 11.53 | 29.08 | 33.86 | 14.95 | 37.31 | 3.16 | 12.02 | -6.98 | 7.52 | 35.86 | 3.40 | 15.25 | 4.80 |
| 143.94 | 26.33 | 61.88 | 30.57 | 72.87 | 41.45 | 0.73 | 4.06 | 19.43 | 5.65 | 45.79 | 64.94 | 46.03 | 10.64 | 13.37 | 10.54 | -4.56 | 25.26 | -3.44 | 22.94 | 12.29 | 23.82 |
| 105.04 | 16.49 | 59.31 | 27.34 | 55.26 | 32.73 | 2.62 | 6.17 | 24.34 | 33.55 | 24.07 | 9.41 | -9.50 | 12.93 | 1.03 | 20.01 | 6.44 | 10.49 | 5.82 | 18.81 | 16.02 | -1.37 |
| 50.78 | 31.91 | 81.99 | 55.97 | 45.23 | 25.92 | -0.78 | 5.94 | 1.60 | 18.56 | 12.03 | 25.78 | 6.87 | 31.40 | 12.05 | 15.13 | -3.26 | 13.77 | 3.45 | 17.80 | 12.88 | 13.97 |
| 19.27 | 49.68 | 30.58 | 49.28 | 21.70 | 33.25 | 1.74 | 4.32 | -3.22 | 12.91 | 38.40 | 30.43 | 11.52 | 43.63 | 21.70 | -1.49 | -0.08 | 8.57 | 21.39 | 12.86 | 2.36 | 10.18 |
| 16.14 | 57.03 | 26.83 | 30.42 | 62.52 | 28.68 | 1.17 | 4.14 | 5.92 | 4.10 | 13.21 | 29.29 | 10.38 | 33.26 | -1.39 | -2.51 | -1.87 | 48.95 | 1.86 | 11.17 | 1.04 | -6.51 |
| 57.71 | 30.22 | 83.41 | 50.01 | 51.86 | 38.77 | 2.03 | 3.48 | 10.45 | 16.30 | 24.51 | 32.39 | 13.48 | 26.27 | -5.97 | 4.30 | 2.50 | 7.17 | 31.98 | 13.70 | -1.22 | 11.10 |
| | | 72.11 | | | | | | | | 31.45 | | | | 17.92 | -0.91 | | 32.82 | 15.43 | | -0.09 | |
| | | | | | | | | | | 19.06 | | | | 8.72 | 19.09 | | 27.69 | | | 5.16 | |

| | | | | | | | | | | | | | | | | | |
|---|---|---|---|---|---|---|---|---|---|---|---|---|---|---|---|---|---|
| | | | | | | | | | | 8.45 | | | | -2.98 | 4.09 | | 12.27 |
| | | | | | | | | | | 35.46 | | | | 37.89 | 21.40 | | 13.17 |
| | | | | | | | | | | 12.65 | | | | 9.78 | 11.18 | | |
| | | | | | | | | | | 28.23 | | | | 0.11 | 11.97 | | |
| | | | | | | | | | | | | | | 12.63 | | | |

**Supplementary Table S3: Experiment 3** – one cell line (2D2), two conditions (LA, NALA) – scRNA data. Blue cells at the bottom reflect the average.

| *ACAN* | | | | *COL1A1* | | | | *COL2A1* | | | |
|---|---|---|---|---|---|---|---|---|---|---|---|
| 2LA | 15LA | 2NALA | 15NALA | 2LA | 15LA | 2NALA | 15NALA | 2LA | 15LA | 2NALA | 15NALA |
| 78.77 | 48.71 | 80.81 | 35.98 | 39.20 | 24.91 | 54.60 | 62.54 | -2.83 | -0.81 | 4.10 | -2.00 |
| 59.52 | 96.74 | 47.15 | 48.64 | 29.01 | 37.63 | 36.88 | 68.53 | -0.27 | 7.11 | 0.18 | -0.08 |
| 61.70 | 30.26 | 71.53 | 73.80 | 39.86 | 53.53 | 44.59 | 52.26 | -1.66 | 10.21 | -5.46 | 3.54 |
| 46.72 | 52.83 | 53.73 | 43.34 | 58.16 | 14.87 | 57.21 | 32.74 | 0.49 | -2.71 | -3.79 | 2.16 |
| 45.44 | 97.75 | 84.28 | 27.96 | 28.29 | 39.65 | 60.68 | 40.84 | 49.31 | 1.23 | 2.66 | -0.59 |
| 64.68 | 44.65 | 32.67 | 25.11 | 18.31 | 49.13 | 76.00 | 49.39 | -0.78 | 9.73 | 4.39 | 12.97 |
| 94.07 | 85.86 | 58.63 | 17.81 | 50.36 | 15.52 | 93.60 | 46.86 | 2.51 | 12.93 | -1.16 | 2.15 |
| 102.73 | 58.33 | 75.63 | 20.20 | 27.06 | 33.55 | 41.77 | 45.04 | 1.57 | 15.88 | -3.81 | 0.78 |
| 71.83 | 42.97 | 14.16 | 35.55 | 35.98 | 40.78 | 41.24 | 41.04 | 5.03 | 2.60 | -0.68 | -1.82 |
| 95.36 | 34.66 | 39.14 | 51.43 | 34.53 | 42.81 | 47.11 | 42.88 | 10.34 | -5.87 | 3.91 | 10.43 |
| 71.96 | 47.78 | 66.42 | 22.34 | 32.02 | 32.48 | 33.43 | 23.91 | -1.02 | 3.71 | -5.10 | 2.15 |
| 42.26 | 70.37 | 66.23 | 18.77 | 37.53 | 19.64 | 48.03 | 62.17 | -3.84 | -4.57 | -1.65 | 7.83 |
| 102.09 | 66.07 | 25.67 | 20.59 | 23.60 | 24.84 | 17.90 | 73.37 | -2.65 | 2.82 | -4.43 | 11.28 |
| 39.60 | 39.55 | 16.56 | 71.72 | 20.05 | 12.72 | 57.38 | 46.15 | 1.69 | 3.46 | 3.27 | 15.24 |
| 75.43 | 57.02 | 79.25 | 77.37 | 26.73 | 52.04 | 47.88 | 48.34 | -1.24 | 8.57 | 3.96 | 7.78 |
| 52.80 | 39.58 | 76.63 | 69.80 | 70.51 | 32.34 | 12.66 | 36.30 | 6.23 | 11.49 | -7.19 | 7.05 |
| 65.07 | 51.80 | 45.48 | 65.57 | 54.88 | 20.00 | 73.88 | 37.63 | -1.11 | 0.35 | -1.52 | 10.80 |
| 82.14 | 81.75 | 29.34 | 72.27 | 25.90 | 23.92 | 78.85 | 30.71 | 3.73 | 1.62 | 3.00 | 0.41 |
| 97.57 | 27.30 | 45.70 | 83.01 | 27.44 | 38.75 | 18.90 | 39.17 | 7.48 | 2.01 | 4.67 | 3.67 |
| 48.92 | 38.13 | 83.47 | 64.88 | 56.11 | 39.33 | 30.54 | 42.84 | 4.87 | -6.42 | 1.69 | 4.08 |
| 87.61 | 47.54 | 56.24 | 91.33 | 26.55 | 83.39 | 25.96 | 49.76 | 2.06 | 3.39 | -0.22 | 0.89 |
| 102.85 | 60.70 | 77.47 | 18.10 | 49.41 | 55.77 | 84.05 | 44.40 | 9.82 | -2.71 | 0.29 | 5.33 |
| 89.45 | 27.22 | 69.68 | 35.44 | 50.61 | 32.88 | 68.63 | 34.65 | 3.94 | -5.21 | 3.99 | 11.75 |
| 94.63 | 75.70 | 61.35 | 31.06 | 17.72 | 52.91 | 60.82 | 78.39 | 9.34 | 0.06 | -4.20 | 4.99 |
| 91.18 | 49.42 | 65.78 | 31.55 | 67.16 | 39.60 | 56.34 | 66.27 | 5.95 | 5.02 | -5.55 | -1.11 |
| 97.14 | 69.55 | 77.84 | 78.73 | 21.08 | 37.31 | 35.74 | 44.49 | -4.67 | 3.22 | -2.17 | 6.32 |
| 88.65 | 34.49 | 42.00 | 63.08 | 76.02 | 52.06 | 11.95 | 37.06 | 1.14 | 10.65 | 1.07 | 2.83 |
| 39.98 | 25.80 | 72.12 | 39.84 | 28.48 | 67.35 | 25.38 | 45.22 | -0.11 | 13.79 | 2.40 | 9.96 |
| 60.03 | 66.01 | 33.48 | 31.11 | 52.15 | 36.36 | 44.03 | 67.70 | -2.75 | 13.13 | -0.44 | 8.20 |
| 47.05 | 39.52 | 52.06 | 66.43 | 66.10 | 35.07 | 25.18 | 73.04 | -4.12 | 6.44 | -1.17 | 0.47 |
| 39.94 | 41.74 | 90.16 | 32.83 | 62.86 | 20.11 | 32.51 | 45.09 | -2.79 | 11.27 | -5.46 | 0.84 |
| 94.95 | 50.04 | 76.52 | 30.13 | 10.69 | 30.88 | 44.71 | 72.94 | -2.18 | 5.57 | -3.42 | -5.20 |
| 96.74 | 54.00 | 65.20 | 33.80 | 19.85 | 34.21 | 39.18 | 71.44 | 1.77 | -2.71 | -1.43 | -0.06 |
| 95.66 | 36.76 | 52.60 | 52.55 | 66.63 | 37.23 | 25.70 | 84.20 | 2.45 | -4.87 | -1.63 | 0.20 |
| 55.34 | 52.49 | 29.91 | 39.24 | 22.16 | 64.02 | 27.32 | 87.40 | -0.55 | 5.21 | -1.81 | 3.75 |
| 73.71 | 52.66 | 57.57 | 46.32 | 39.23 | 46.40 | 45.16 | 52.13 | 12.06 | 3.87 | -0.65 | 4.20 |
| | | | | | 38.17 | | | 8.72 | | | |
| | | | | | | | | 3.19 | | | |
| *ALPL* | | | | *KI67* | | | | *SIRT6* | | | |
| 2LA | 15LA | 2NALA | 15NALA | 2LA | 15LA | 2NALA | 15NALA | 2LA | 15LA | 2NALA | 15NALA |
| 28.26 | 76.15 | 44.69 | 40.12 | -2.59 | -4.42 | -5.98 | 9.07 | 95.39 | 20.24 | 81.97 | 22.71 |
| 54.20 | 87.45 | 95.42 | 74.80 | 2.26 | 1.52 | -8.76 | 12.20 | 92.62 | 27.28 | 23.04 | 53.15 |
| 49.94 | 85.68 | 93.52 | 37.22 | 5.65 | 5.42 | 1.72 | 24.30 | 65.40 | 61.57 | 30.97 | 76.21 |
| 64.70 | 38.97 | 88.94 | 65.63 | 7.06 | 4.82 | 1.45 | 2.66 | 84.55 | 78.68 | 41.64 | 17.29 |
| 84.03 | 76.32 | 92.14 | 57.74 | -3.04 | -4.80 | -7.65 | 32.03 | 92.91 | 44.14 | 70.54 | 81.91 |
| 23.47 | 96.43 | 53.42 | 11.78 | -1.73 | -1.41 | -4.77 | 19.95 | 60.46 | 21.12 | 85.32 | 49.80 |
| 55.63 | 57.64 | 49.15 | 64.97 | -5.26 | 0.81 | -0.69 | 9.02 | 90.68 | 78.04 | 71.56 | 88.57 |
| 43.82 | 25.85 | 88.13 | 65.13 | -0.02 | 0.52 | 3.80 | 10.77 | 83.96 | 25.87 | 54.81 | 13.91 |
| 87.77 | 95.60 | 76.88 | 61.76 | 6.59 | 0.09 | 2.16 | -3.14 | 86.71 | 27.65 | 79.35 | 56.66 |
| 47.48 | 77.40 | 64.13 | 71.46 | 1.29 | -0.12 | -0.27 | -1.34 | 43.42 | 43.18 | 51.92 | 15.86 |
| 80.56 | 52.40 | 85.22 | 69.34 | 4.58 | 3.26 | 4.27 | -5.29 | 80.24 | 25.30 | 68.96 | 23.80 |
| 87.71 | 88.16 | 89.95 | 93.95 | 0.99 | 6.58 | -0.46 | -2.23 | 86.67 | 36.78 | 27.02 | 55.45 |
| 94.11 | 83.90 | 69.42 | 82.53 | 0.68 | 1.01 | 2.91 | 0.95 | 16.61 | 20.08 | 9.27 | 15.32 |
| 23.63 | 70.30 | -2.46 | 75.35 | 3.45 | -0.47 | 9.63 | -3.17 | 78.94 | 6.15 | 29.07 | 8.64 |
| 87.84 | 44.86 | 64.58 | 33.72 | 1.01 | 7.77 | 3.29 | 6.53 | 79.55 | 69.06 | 52.32 | 43.49 |
| 88.72 | 44.79 | 66.93 | 56.77 | -1.86 | -3.48 | 2.43 | 1.37 | 36.18 | 49.08 | 72.12 | 19.96 |
| 44.69 | 64.65 | 45.73 | 22.04 | 0.33 | -0.66 | 3.96 | 29.65 | 56.31 | 50.98 | 80.69 | 45.04 |
| 79.11 | 33.81 | 52.17 | 77.45 | -2.39 | 0.05 | -0.75 | 20.19 | 65.76 | 34.05 | 62.24 | 78.84 |
| 75.79 | 86.91 | 80.01 | 80.58 | -5.16 | -3.91 | -1.41 | 1.75 | 16.64 | 32.28 | 40.05 | 14.75 |
| 85.50 | 78.27 | 82.86 | 71.74 | 10.87 | -2.08 | 7.18 | 6.03 | 12.89 | 29.15 | 72.36 | 10.80 |
| 94.57 | 80.03 | 75.24 | 61.82 | -3.83 | -1.16 | 10.71 | -2.05 | 19.29 | 19.50 | 46.23 | 4.31 |
| 37.90 | 90.01 | 43.25 | 59.62 | -0.76 | 0.93 | 6.77 | 10.51 | 87.85 | 78.82 | 63.62 | 13.04 |
| 85.19 | 89.73 | 62.67 | 95.47 | 0.28 | -4.88 | -0.86 | 9.84 | 18.63 | 56.49 | 73.30 | 30.46 |
| 90.86 | 82.70 | 37.50 | 58.40 | -4.21 | -2.72 | 4.64 | 1.52 | 34.20 | 13.39 | 70.77 | 43.60 |
| 51.97 | 72.87 | 80.26 | 85.48 | -1.53 | 4.43 | -4.92 | 6.18 | 19.18 | 11.59 | 58.04 | 62.09 |
| 48.54 | 51.62 | 83.13 | 39.18 | 7.44 | 0.02 | 1.63 | -0.26 | 87.03 | 75.93 | 93.61 | 72.54 |
| 92.06 | 56.20 | 79.41 | 62.98 | 3.84 | -1.19 | 7.51 | 15.84 | 88.98 | 74.05 | 92.46 | 49.92 |
| 95.36 | 63.39 | 87.72 | 93.01 | 2.59 | -1.23 | 0.13 | -4.15 | 18.04 | 86.92 | 81.70 | 62.41 |
| 34.20 | 94.88 | 78.03 | 96.49 | 3.35 | 8.24 | 10.34 | 0.60 | 17.66 | 91.24 | 67.79 | 8.75 |
| 86.54 | 8.47 | 75.26 | 78.73 | 2.39 | -1.51 | 6.84 | 2.24 | 63.63 | 18.79 | 18.14 | 32.19 |
| 76.88 | 72.38 | 83.18 | 94.75 | 0.46 | 5.58 | 1.70 | 1.39 | 3.68 | 66.21 | 72.51 | 38.81 |
| 38.01 | 31.61 | 86.47 | 91.38 | -1.56 | 9.91 | 22.93 | -1.47 | 47.50 | 82.67 | 86.10 | 56.31 |
| 84.92 | 57.02 | 94.66 | 87.00 | -1.05 | 2.93 | 13.32 | -7.61 | 79.57 | 62.77 | 81.60 | 0.73 |
| 67.63 | 28.52 | 95.58 | 92.19 | 0.47 | -1.12 | 2.06 | -0.73 | 85.55 | 17.98 | 52.06 | 50.15 |
| 83.71 | 62.89 | 79.96 | 68.95 | 1.51 | 1.08 | -0.39 | 6.19 | 85.00 | 101.81 | 84.03 | 46.76 |
| 67.29 | 64.31 | 72.09 | 67.99 | -0.90 | -4.36 | 2.70 | 5.98 | 59.48 | 46.82 | 61.35 | 38.98 |
| | 65.89 | | | 0.87 | 0.71 | | | | | | |
